# Transient association of the microtubule-branching factor augmin with the Retromer-demarcated endosomal retrieval subdomain

**DOI:** 10.64898/2026.12.01.770515

**Authors:** Carlos Antón-Plágaro, Philip A. Lewis, Kate J. Heesom, Kevin A. Wilkinson, Peter J. Cullen

## Abstract

The endosomal network mediates the sorting of hundreds of integral membrane proteins to multiple destinations including recycling to the plasma membrane or transport to the lysosomes for degradation. Mounting evidence supports a critical role for the actin and microtubule cytoskeleton in this process through motor protein positioning of endosomes and force generation during transport carrier formation and movement. *De novo* microtubule formation mediated by the γ-tubulin ring complex (γ-TuRC) has been suggested to occur at the Golgi apparatus and some endosomes. Here, using unbiased proteomics, biochemistry, live-cell imaging, and cellular biology, we show the dynamic and transient association of the augmin complex, previously implicated in positioning of γ-TuRC at pre-existing microtubules for microtubule branching, with the Retromer-demarcated endosomal retrieval subdomain. We show that the augmin complex associates with the ESCPE-1 subunit SNX2 and contributes to endosomal sorting of GLUT1 in HeLa and GluA1 and GluA2 AMPA receptor subunits in mature neurons independently of its role in chromosomal segregation and neuronal development. Taken alongside the previous identification of the association between the retrieval subdomain component ANKRD50 and γ-TuRC, our data support a model of microtubule branching at the endosomal retrieval subdomain during tubular-vesicular based cargo recycling.

## INTRODUCTION

The principal function of the endosomal network is to sort hundreds of integral membrane proteins between various cellular destinations, including degradation within lysosomes and recycling and reuse at the cell surface (Cullen and Steinberg, 2018; Gopaldass et al., 2024; Collins and Cullen, 2025). To achieve such sorting, endosomes must engage with the actin and microtubule cytoskeleton (Simonetti and Cullen, 2019; Jongsma et al., 2023; Redpath and Ananthanarayanan, 2023). Coupling to dynein, kinesin and myosin motor proteins modulates the cytoplasmic positioning of maturing and recycling endosomes, generates local forces that aid membrane remodeling during the biogenesis of tubular-vesicular carriers, and promotes the short- and long-range transport of these carriers between endosomes and their cellular destinations (Jongsma et al., 2023; Gopaldass et al., 2024).

Endosomes also act as platforms for ARP2/3-dependent nucleation of highly localized branched actin networks that aid the spatial organization of membrane subdomains (Puthenveedu et al., 2010; Norris and Grant, 2020). Chief among the activators of endosomal ARP2/3 is the WASH complex (Derivery et al., 2009; Gomez and Billadeau, 2009; Jia et al., 2010). Principally recruited to endosomes through binding to Retromer (Gomez and Billadeau, 2009; Harbour et al., 2012; Jia et al., 2012; Helfer et al., 2013; Guo et al., 2024; Romano-Moreno et al., 2024), WASH-dependent actin polymerization aids the formation and stabilization of the retrieval subdomain, a specialized nanodomain that constitutes the functional unit for orchestrating integral protein recycling away from the lysosomal degradative fate (Norris and Grant, 2020).

The retrieval subdomain constitutes a focal point for the sequence-dependent recognition of integral proteins (Harterink et al., 2011; Temkin et al., 2011; Steinberg et al., 2013; Lucas et al., 2016; McNally et al., 2017; Butkovic et al., 2024; Singla et al., 2024; Martin-Gonzalez et al., 2025). A morphological feature of this subdomain is the presence of tubular profiles that bud into the cytoplasm and undergo scission to form transport carriers enriched in captured recycling proteins (Klumperman and Raposo, 2014). Among the components generating these profiles are Retromer and the SNX-BAR-containing ESCPE-1 complex, a heterodimer of SNX1 or SNX2 with SNX5 or SNX6 (Carlton et al., 2004; Kovtun et al., 2018; Simonetti et al., 2019; Leneva et al., 2021; Lopez-Robles et al., 2023; Pardo-Pinon et al., 2026). Through a poorly understood integration of localized pushing forces generated by WASH-mediated F-actin polymerization with pulling forces generated through SNX-BAR association with dynein–dynactin and kinesin microtubule motors (Traer et al., 2007; Wassmer et al., 2009; Hong et al., 2009; Hunt et al., 2013; Niu et al., 2013), endosomal recycling tubules are formed and undergo scission (Courtellemont et al., 2022; De Leo and Mayer, 2026).

How the microtubules engaged by these motors are organized at endosomes is less clear. Evidence that the WASH complex associates with γ-tubulin and with dynactin to prime ARP2/3-mediated branched actin suggests one possible mechanism for coordinating the two cytoskeletal systems (Gomez and Billadeau, 2009; Monfregola et al., 2010; Fokin et al., 2021; Fokin and Gautreau, 2021). At microtubule-organizing centers, the γ-tubulin ring complex (γ-TuRC), with its exposed γ-tubulin, interacts with α/β-tubulin to template and catalyze microtubule assembly (Thawani and Petry, 2021). The octameric augmin complex serves to recruit the γ-TuRC onto pre-existing microtubules to nucleate the formation of new, branching microtubules (Roostalu and Surrey, 2017; Akhmanova and Kapitein, 2022). Augmin is essential for spindle microtubule generation and chromosome segregation during mitosis (Goshima et al., 2008; Zhu et al., 2008; Uehara et al., 2009) and, in post-mitotic neurons, for non-centrosomal microtubule organization during neuronal development (Sánchez-Huertas et al., 2016; Cunha-Ferreira et al., 2018). Endosomes have also been observed to act as sites for microtubule nucleation (Hehnly and Doxsey, 2014; Liang et al., 2020; Weiner et al., 2020), although the machinery involved remains poorly defined.

BioID1-based proximity proteomics of Retromer has recently provided biochemical detail of the constituents and organization of the retrieval subdomain (Anton-Plagaro et al., 2025). Structurally guided placement of BioID1 identified the proximity proteomes of the membrane-proximal and membrane-distal layers of membrane-assembled Retromer (Anton-Plagaro et al., 2025). Aside from the WASH complex, this revealed the presence of ANKRD50, a SNX27-Retromer accessory protein that interacts with the γ-TuRC (McGough et al., 2014; Kvainickas et al., 2017), and four subunits of the augmin complex (Anton-Plagaro et al., 2025), raising the possibility that the microtubule-branching machinery operates at the retrieval subdomain.

Here, using unbiased proteomics, biochemistry, live-cell imaging and cell biology, we show a dynamic and transient association of the augmin complex with Retromer-labelled endosomes, and an association of augmin with the ESCPE-1 subunit SNX2. Using acute suppression in HeLa cells and in mature, post-mitotic neurons to limit confounding effects of augmin’s roles in mitosis and neuronal development, we show that augmin is required for the endosomal sorting of GLUT1 and of the GluA1 and GluA2 AMPA receptor subunits. These data suggest that localized microtubule branching may contribute to tubular-vesicular cargo recycling from the retrieval subdomain.

## RESULTS

### Interactome analysis of the augmin complex reveals enrichment of the SNX2 subunit of ESCPE-1

Recently, we established a BioID1-based proximity proteomic methodology to identify the membrane proximal and membrane distal proximity proteomes of endosome-associated Retromer (Anton-Plagaro et al., 2025). This identified the known core components of the endosomal retrieval subdomain including the WASH and Commander complexes, selected sorting nexin cargo adaptors, and known Retromer accessory proteins (Anton-Plagaro et al., 2025). Additionally, several subunits of the augmin complex, HAUS2, HAUS5, HAUS6 and HAUS8, were specifically enriched in the membrane distal Retromer proximity proteome (Anton-Plagaro et al., 2025).

The octameric augmin complex, composed of HAUS1-8 subunits, is a highly flexible, elongated structure approximately 45 nm in length formed from a V-shaped ‘head’ that connects via a ‘neck’ region to extended ‘legs’, that themselves associate with the γ-TuRC (Fig. 1A) (Gabel et al., 2022; Travis et al., 2023; Ashaduzzaman et al., 2025; Gao et al., 2025; Würtz et al., 2025). HAUS2, HAUS6, HAUS7 and HAUS8 form the head, with HAUS1, HAUS3, HAUS4 and HAUS5 forming the legs (Gabel et al., 2022). The selective enrichment of head subunits, HAUS2, HAUS6, and HAUS8 in the Retromer proximity proteome is suggestive of the augmin complex adopting an orientation such that its head region is within approximately 10 nm of the Retromer-demarcated endosomal retrieval subdomain -HAUS5 forms an elongated coiled-coil linking the head region to the legs (Gabel et al., 2022).

**Figure 1.**
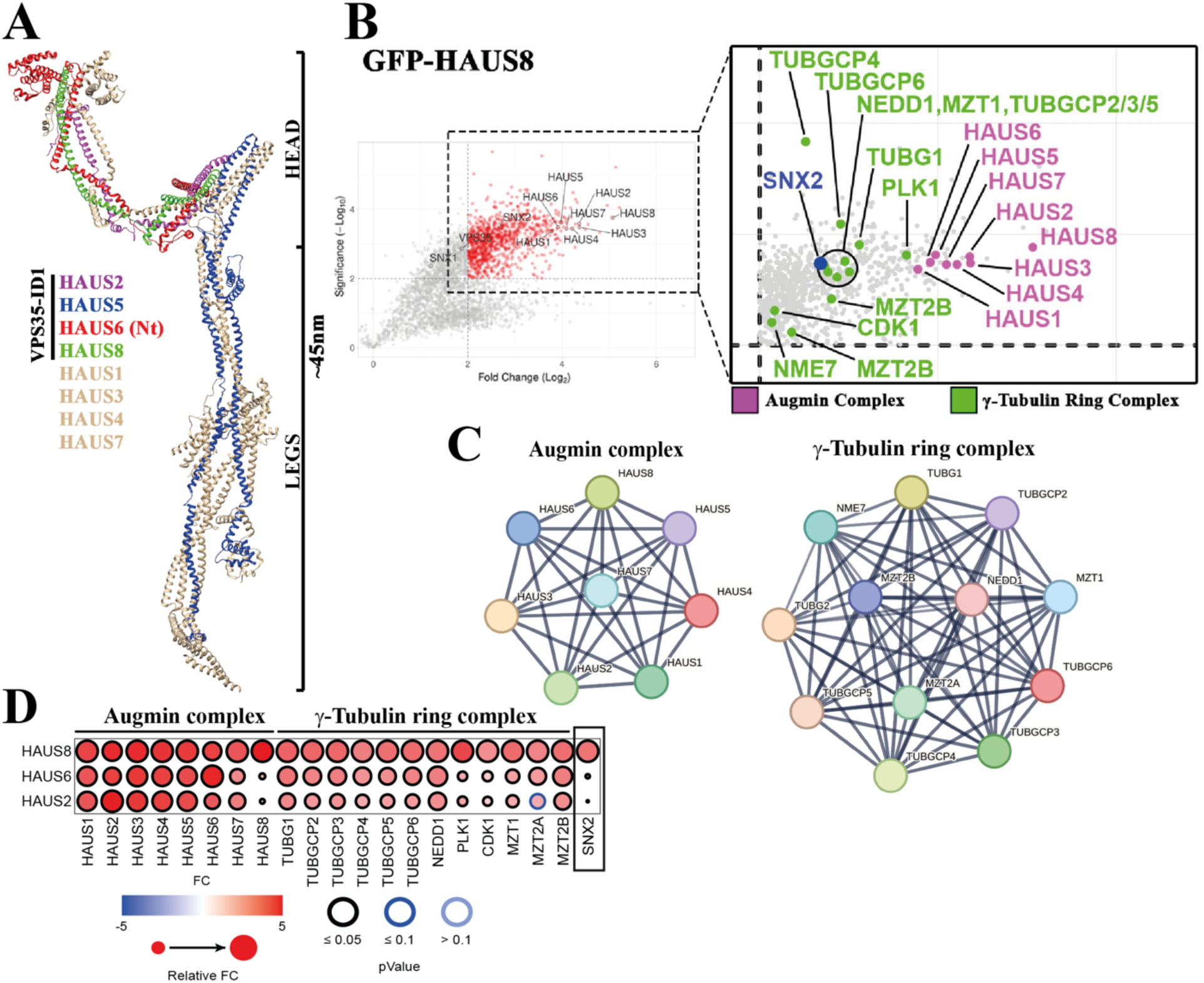
Interactome analysis of HAUS2, HAUS6 and HAUS8. **(A)** Edited version of the cryo-EM structure of the human augmin complex (PDB:7SQK, Gabel et al., 2022) highlighting HAUS subunits detected in close proximity to Retromer complex (Anton-Plagaro et al., 2025). **(B)** Volcano plot representing the protein interactome of GFP-HAUS8. n=4 independent experiments, standard two-sided t-test analysis. X-axis denotes Fold Change (FC) in Log_2_ scale and Y-axis statistical significance in -Log_10_ scale format; for reference, 2 -Log_10_ is equal to 0.01 p-value. The right inset is a magnification showing only significant proteins (≥ 2) with FC ≥ 2. In magenta, HAUS subunits, in green, γ-TuRC proteins and other previously associated, in blue, SNX2. Note other endosomal protein like VPS35 or SNX1 are detected but out of this top quadrant. **(C)** Example of Protein-Protein Interaction networks formed by proteins detected in the GFP-HAUS8 interactome. **(D)** Dot plot showing the comparison of FC (Log2) and significance of selected interactors found in the 3 interactomes from Fig. 1B and Supp. Fig. 1C and D. See extended information at Supp. Fig. 1.

To detect a potential interaction of the augmin complex with endosomal proteins we performed an unbiased interactome screen of GFP-HAUS2, GFP-HAUS6 and GFP-HAUS8 stably expressed in HEK293T cells (Fig. 1B and Supp. Fig. 1). Following GFP-nanotrap immunoisolation and TMT-based quantitative proteomics, all interactomes validated enrichment of all other augmin subunits and many subunits of the γ-TuRC (Fig. 1C and 1D). Interestingly, the SNX2 subunit of the retrieval subdomain ESCPE-1 complex was also detected among the top hits of the HAUS8 interactome (Log_2_ FC > 2, -Log_10_ statistical significance > 2). This association appeared specific to HAUS8 as SNX2 was not enriched in the HAUS2 or HAUS6 interactomes (Fig. 1D and Supp. Fig. 1).

Gene Ontology (GO) analysis revealed the expected enrichment of proteins implicated in cell cycle and chromosome organization (Supp. Fig. 1E), consistent with augmin’s well described role in these processes (Goshima et al., 2008, Zhu et al., 2008, Uehara et al., 2009), ‘vesicle-mediated transport’ and ‘positive regulation of organelle organization’ were also enriched GO terms.

### HAUS8 engages with ESCPE-1

To gain insight into the potential interaction between the augmin and ESCPE-1 complexes, we first validated the specific interaction of HAUS8 with SNX2 within the context of several retrieval subdomain proteins (Fig. 2A, B and Supp. Fig. 2A). GFP-nanotrap immunoisolation of stably expressed GFP-HAUS2, GFP-HAUS6, and GFP-HAUS8 in HEK293T cells confirmed the association of HAUS8 with endogenous SNX2 and a less pronounced interaction with SNX1. Although Retromer subunits were detected at low enrichment in the HAUS interactome datasets (Fig. 1B and Supp. Fig. 1C, D), these associations were not confirmed by immunoblotting. Other subunits of the ESCPE-1 complex, SNX5 and SNX6, the Retriever subunit VPS26C, and the Retriever cargo adaptor SNX17 or the Retromer cargo adaptor SNX27 were also not detected (Fig. 2A, B and Supp Fig. 2A).

**Figure 2.**
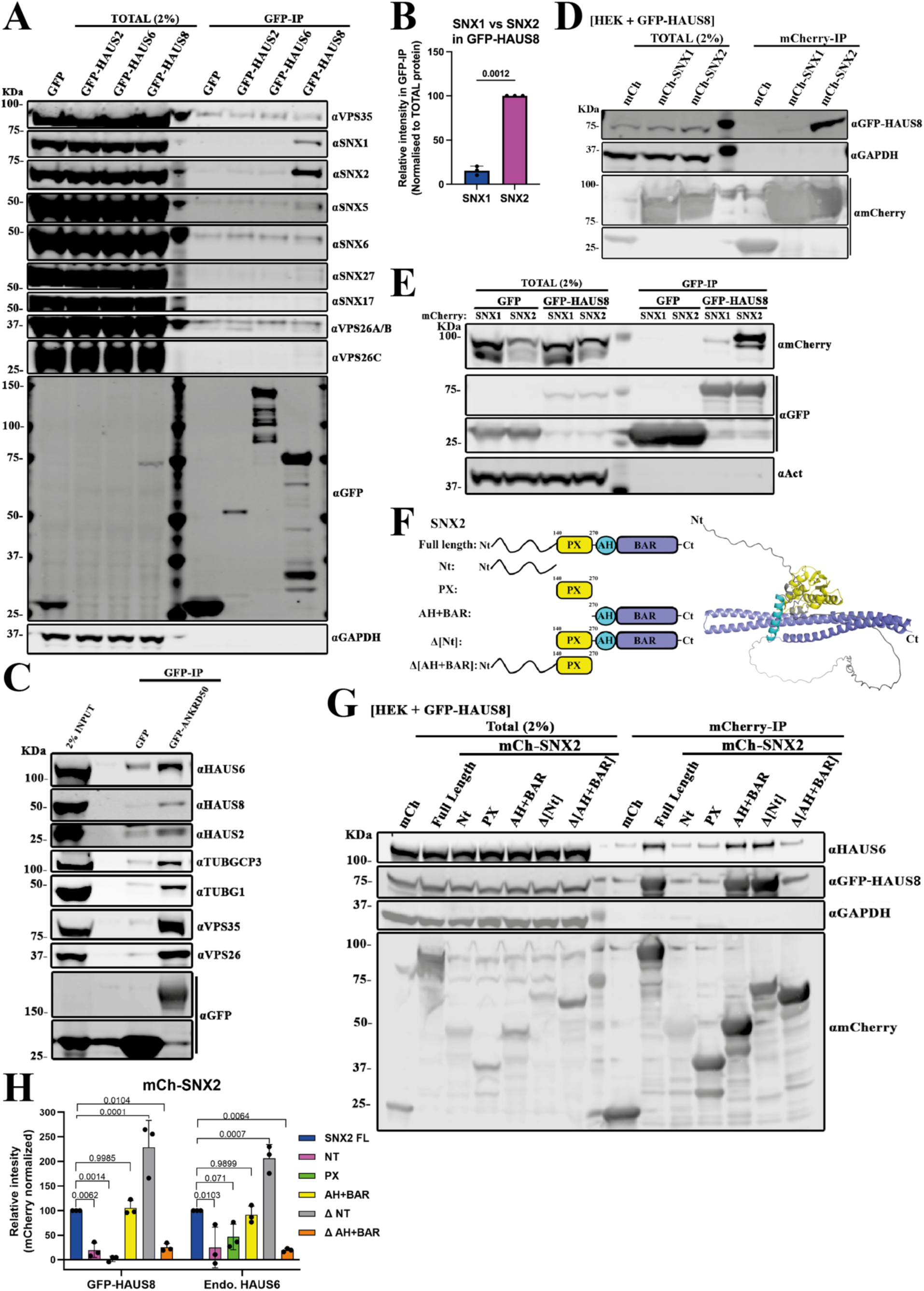
Proteins and domains implicated in augmin and γ-TuRC interaction with endosomal retrieval subdomain. **(A)** GFP-nanotrap immunoisolation of GFP-HAUS2, GFP-HAUS6 and GFP-HAUS8 after transfection in HEK293T. **(B)** Quantitation and statistical analysis of relative band intensity for the SNX1 and SNX2 proteins in GFP-HAUS8 IP normalized to totals from A. To have a comparison between 2 different proteins, we first quantified independently SNX1 and SNX2 intensities in the IP, including background subtraction. Then, SNX1 and SNX2 bands in GFP-HAUS8 IP were normalized with the intensity in the GFP-HAUS8 total bands. n = 3 independent experiments, two-sided t test analysis, error bars represent standard deviation (SD). **(C)** GFP-nanotrap immunoisolation of GFP-ANKRD50 after transfection in HEK293T showing differential interactions with Retromer, γ-TuRC and augmin subunits. Representative WB from 3 independent experiments. **(D)** Single western blot experiment showing mCherry-nanotrap immunoisolation of mCherry-SNX1 and mCherry-SNX2 after co-transfection of HEK293T with GFP-HAUS8. **(E)** Single western blot experiment showing GFP-nanotrap immunoisolation of GFP-HAUS8 after co-transfection of HEK293T with mCherry-SNX1 or mCherry-SNX2. **(F)** Structural domains of SNX2 and truncated mutants generated. Left panel: scheme representing SNX2 truncated mutants compared to full length version. Right panel: 3D model of SNX2 generated with AlphaFold3 (Jumper et al., 2021; Mirdita et al., 2022; Abramson et al., 2024) showing the same color code as in left panel. **(G)** mCherry-nanotrap immunoisolation of mCherry-SNX2, full length and truncated mutants, after co-transfection of HEK293T with GFP-HAUS8. **(H)** Quantitation and statistical analysis of relative band intensity for the indicated proteins normalized to mCherry intensity in the mCherry-IP from G. n = 3 independent experiments, 1-way ANOVA with Dunnett’s multiple comparison analysis, data presented as mean values relative to SNX2 full length and error bars represent SD. See extended information at Supp. Fig. 2.

ANKRD50 has been identified as an interactor of the SNX27-Retromer complex (McGough et al., 2014) and the γ-TuRC (Kvainickas et al., 2017) and within cells ANKRD50 is located in proximity to the Retromer retrieval subdomain (Anton-Plagaro et al., 2025). GFP nanotrap immunoisolation of ANKRD50 confirmed its association with γ-TuRC and Retromer (Kvainickas et al., 2017) but also identified an association with HAUS proteins (Fig. 2C).

At the endosomal retrieval subdomain, paralogue sorting nexins SNX1 and SNX2 together with SNX5 and SNX6 assemble to form the ESCPE-1 complex, a key Bin-Amphiphysin-Rvs (BAR) domain-containing complex required for tubular-based endosomal cargo recycling (Carlton et al., 2004; van Weering et al., 2012; Simonetti et al., 2019). To compare more in detail the specificity of HAUS8 interaction between SNX2 and SNX1, we co-expressed GFP-HAUS8 with mCherry-SNX1 or mCherry-SNX2 and performed mCherry-immunoprecipitations (Fig. 2D). This confirmed an association of mCherry-SNX2 with GFP-HAUS8, an interaction not readily detected with mCherry-SNX1. In the reciprocal experiment, GFP nanotrap immunoisolation of GFP-HAUS8 confirmed the specificity for association with mCherry-SNX2 (Fig. 2E).

Next, we explored the relevance of the structural domains of SNX2 for its association with HAUS8. We engineered a panel of mCherry-tagged SNX2 domain mutants (Fig. 2F) and co-expressed these with GFP-HAUS8. mCherry immunoisolation revealed that the region comprising the amphipathic helix (AH) and BAR domain of SNX2 was the minimal unit required for HAUS8 association: the co-immunoprecipitation of endogenous HAUS6 being consistent with the isolation of the whole augmin complex under these conditions (Fig. 2G, H).

Quantitatively, the strongest interaction with GFP-HAUS8 and with endogenous HAUS6, was with the ΔNt truncation in which the unstructured amino-terminal region of SNX2 was deleted (Fig. 2G, H). Confocal imaging of these SNX2 truncated versions transiently expressed in HeLa cells showed that the ΔNt truncation preserved colocalization with Retromer decorated endosomes, a localization that was reduced with the other mutants (Supp. Fig. 2B). These results suggest that SNX2 associates with the augmin complex through its AH-BAR region, an interaction that is increased when the PX domain concentrates SNX2 at the endosomal retrieval subdomain.

### Perturbation of augmin affects endosomal cargo recycling

To gain insight on the potential role of the augmin complex at the endosomal retrieval subdomain, we first analyzed the distribution of the augmin complex in HeLa cells using immunofluorescence (IF) and confocal imaging. Endogenous HAUS2 showed a widespread distribution with a small fraction colocalizing with endogenous Retromer labelled endosomes (Supp. Fig. 3A). Transient expression of GFP-HAUS2 revealed co-localization of augmin on a sub-population of Retromer labelled endosomes and endosomes labelled with the ESCPE-1 subunit SNX1, a marker of the tubular endosomal network (Fig. 3A). Live cell imaging of GFP-HAUS2 and mCherry-SNX1 revealed multiple patterns of interaction with HAUS2 being recruited to ESCPE-1 endosomes and ESCPE-1 endosomes attaching to pre-existing HAUS2 structures (Fig. 3B-D, Supp. Fig. 3B). These data are consistent with a dynamic and transient association of the augmin complex to Retromer endosomes and the ESCPE-1 demarcated tubular endosomal network.

**Figure 3.**
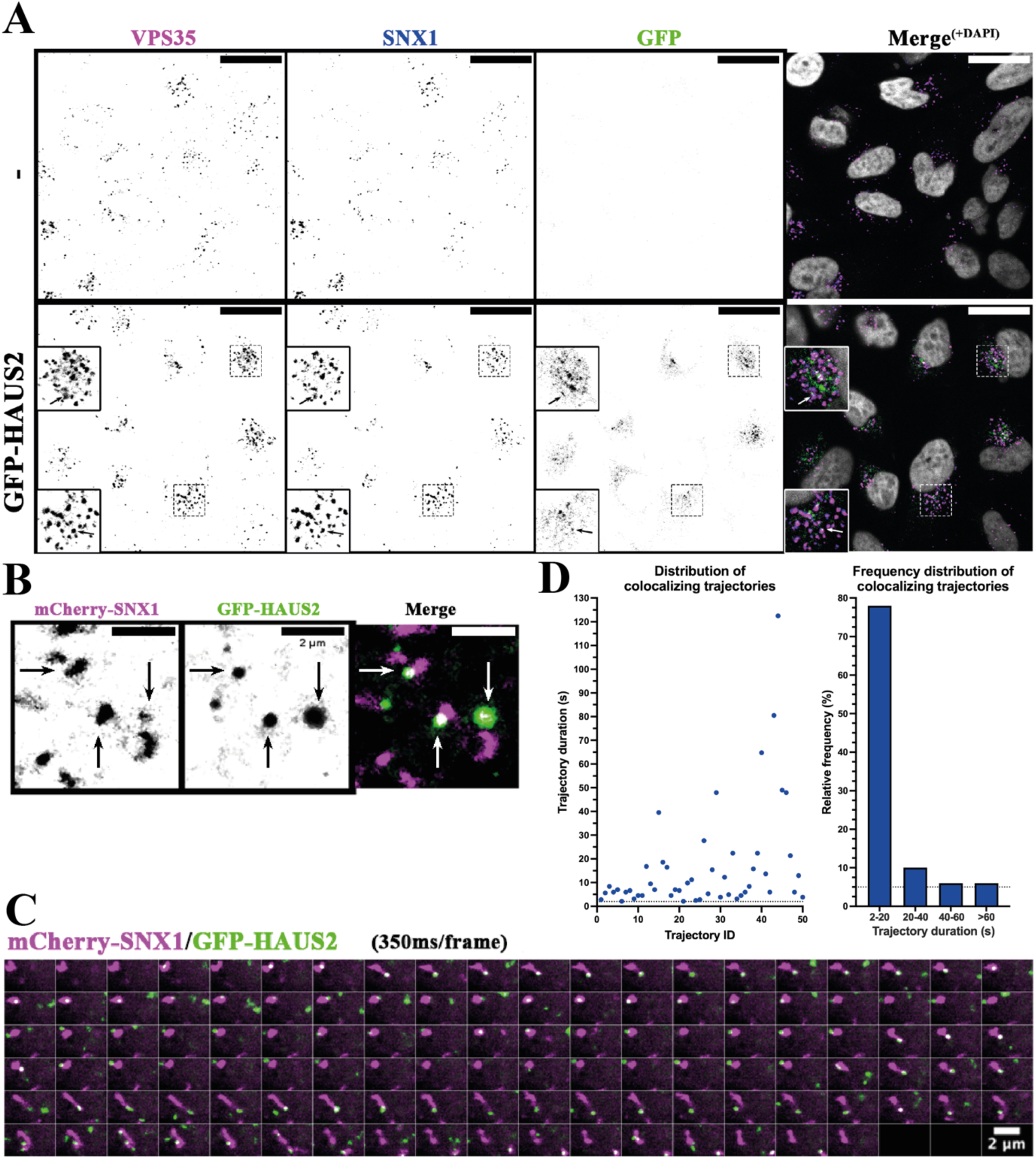
Microscopy showing transient recruitment of augmin complex over endosomal retrieval subdomain in HeLa cells. **(A)** Confocal images of HeLa cells after 24 hs of transfection with GFP-HAUS2 showing a small proportion of GFP-HAUS2 dots colocalizing or in close proximity to Retromer and SNX1 positive endosomes. Representative images from 2 independent experiments. Insets are 2x magnifications. Scale bar, 20 μm. **(B)** High resolution images from live-cell imaging of HeLa cells after 24 hs co-transfection with mCherry-SNX1 and GFP-HAUS2 using dual camera Spinning disk SoRa microscopy system. The selected images show the transient colocalization of GFP-HAUS2 dots over tubular endosomes covered with mCherry-SNX1. Scale bar, 2 μm. **(C)** Montage showing a selected transient interaction between a mCherry-SNX1 tubular endosome and a GFP-HAUS2 dot from experiment B. Different kind of transient interactions of mCherry-SNX1 – GFP-HAUS2 dynamic structures were detected. Trajectories from 3 independent experiments were analyzed. More examples of transient interactions as well as an explanation of the sequential order of the images in the montages are included at Supp. Fig. 3B. Scale bar, 2 μm. **(D)** Quantitation of duration of colocalizing trajectories of mCherry-SNX1 covered endosomes and GFP-HAUS2 dots from B-C experiment. See details on quantitation in materials and methods section. Left graph shows the duration of 50 colocalizing trajectories collected from 3 independent experiments. Right graph shows the relative frequency of the trajectories clustered by the indicated duration. See that only a small proportion last more than 20 seconds.

GLUT1/SLC2A1 is a plasma membrane glucose transporter whose endocytic recycling depends on SNX27-Retromer and ESCPE-1 complexes (Steinberg et al., 2013, Simonetti et al., 2022). To uncover a potential role of the augmin complex on Retromer and/or ESCPE-1 function we tested GLUT1 distribution in HeLa cells upon augmin disruption. CRISPR KO of *HAUS2* and *HAUS6* showed a modest redistribution of GLUT1 as well as the late endosomal marker LAMP1 (Supp. Fig. 4). However, with this approach we cannot exclude indirect effects associated to the function of augmin in chromosomal segregation during mitosis. Therefore, to study the role of the augmin complex in endosomal biology independently of its mitotic role (Goshima et al., 2008, Zhu et al., 2008, Uehara et al., 2009), we tested the effect of *HAUS6* suppression using shRNA lentivirally delivered in HeLa cells. After 48 hs of lentiviral shRNA delivery, we achieved ∼50% reduction of HAUS6 levels with a concomitant reduction in the levels of HAUS2 and HAUS8 (Supp. Fig. 5A). At this time point immunofluorescent imaging revealed an alteration in GLUT1 distribution, including a small increase in the colocalization with LAMP1 late endosomal marker (Fig. 4A, B). However, we did not see major disturbances of the microtubule cytoskeleton or integrinα5 distribution, a cargo protein whose endocytic recycling is independent of Retromer/ESCPE-1 complexes (Supp. Fig. 5B, C).

**Figure 4.**
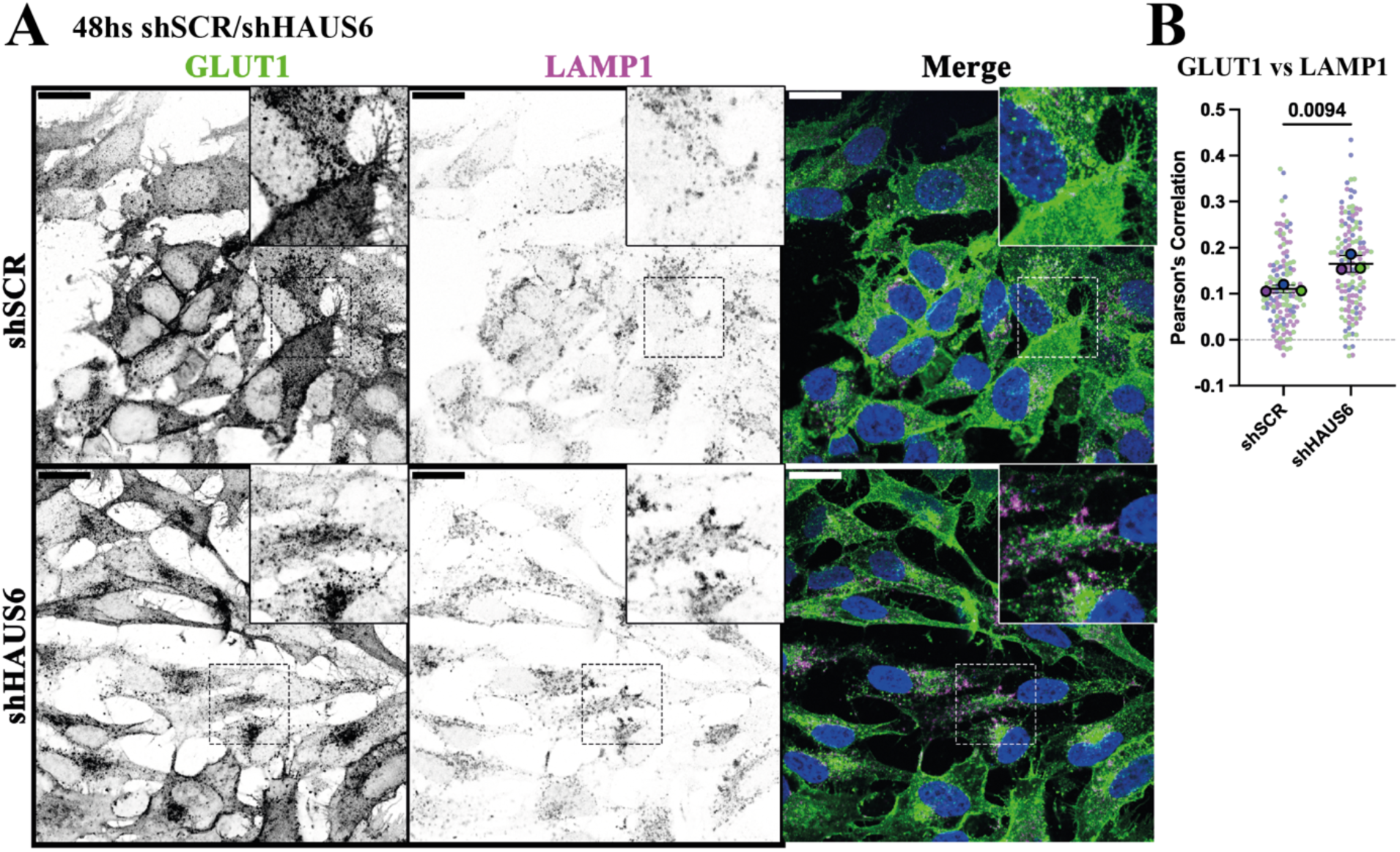
Acute and partial suppression of *HAUS6* affects GLUT1 Retromer cargo distribution in HeLa cells. **(A)** Confocal images of Retromer-cargo GLUT1 and late endosomal marker LAMP1 in HeLa cells after 48 hours of lentiviral transduction for shRNA-based suppression with control shSCR or shHAUS6. Insets are 2x magnifications. Scale bar, 20 μm. See that acute and partial suppression of *HAUS6* (see western blot in Supp. Fig. 5A) was enough to start perturbing global distribution of GLUT1. **(B)** Quantitation of GLUT1-LAMP1 colocalization from experiment A, showing a small but significant increase after *HAUS6* suppression. Pearson’s coefficients for individual cells and experiment means are presented by smaller and larger circles, respectively, colored according to the independent experiment. The means (n = 3) were compared using a two-tailed unpaired t test. Error bars represent SD.

**Figure 5.**
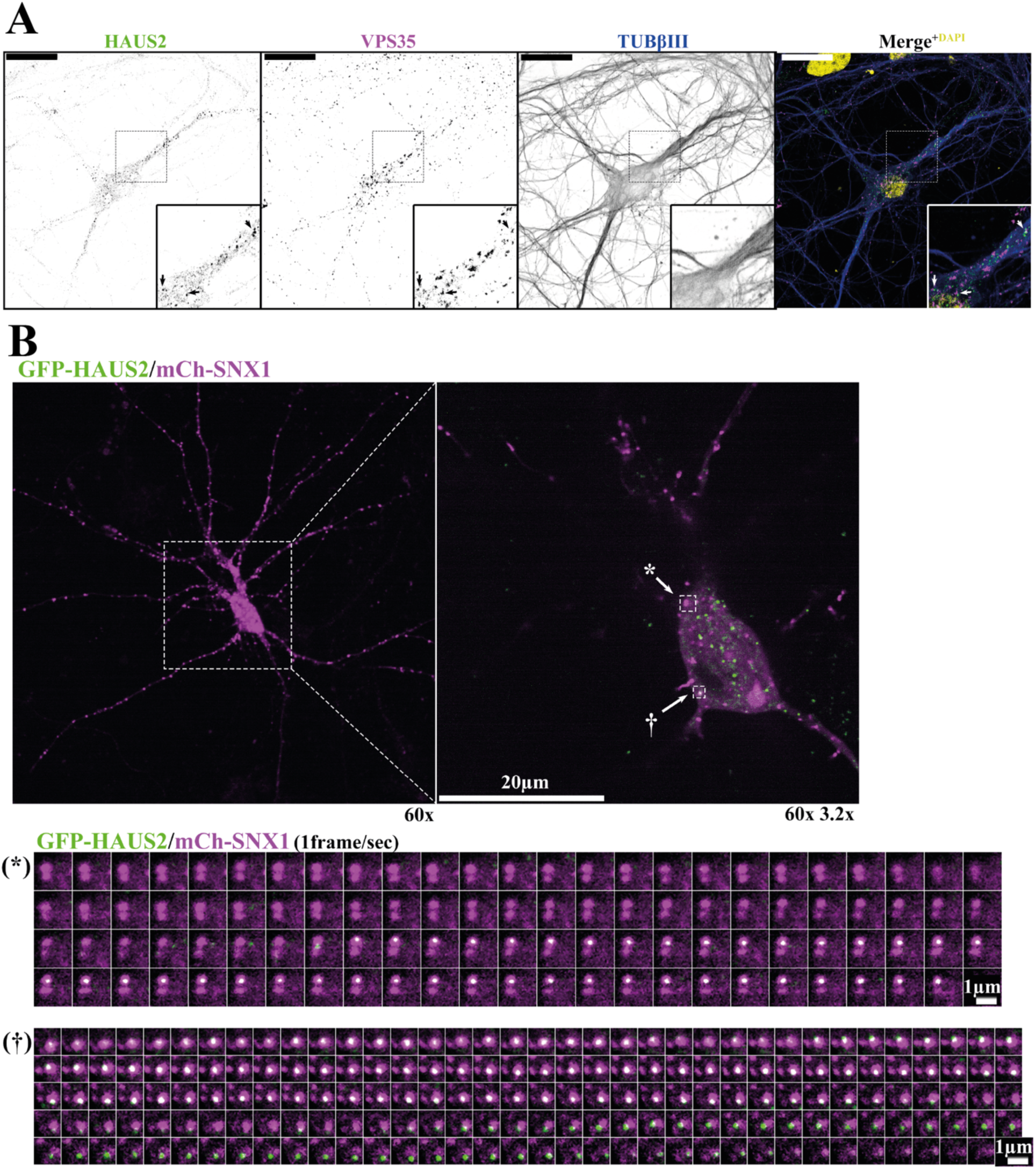
Microscopy showing transient recruitment of augmin complex over endosomal retrieval subdomain in rat mature neurons. **(A)** Confocal images of primary cultures of rat hippocampal neurons at DIV12 showing a small proportion of HAUS2 positive dots colocalizing or in close proximity to Retromer positive endosomes. Representative images from 2 independent experiments. Insets are 2x magnifications. Scale bar, 20 μm. **(B)** High resolution images from live-cell imaging of primary cultures of rat hippocampal neurons at DIV12-13 after 24-48 hours of co-transfection with mCherry-SNX1 and GFP-HAUS2 using dual camera Spinning disk SoRa microscopy system. The selected images and montages show the transient colocalization of GFP-HAUS2 dots over endosomes covered with mCherry-SNX1. Trajectories from 3 independent experiments were analyzed. More examples of transient interactions included at Supp. Fig. 6B. Scale bar at soma 20 μm, at montages 1 μm.

Other than its role in chromosomal segregation, the augmin complex has been implicated in non-centrosomal microtubule organization in post-mitotic neurons, and its suppression perturbs neuronal development (Sanchez-Huertas et al., 2016, Cunha-Ferreira et al., 2018). Therefore, to study the potential function of the augmin complex on endosomal biology independently of its role in mitosis and neuronal development, we analyzed the augmin complex in primary cultures of mature rat neuronal cultures. In hippocampal mature neurons, confocal imaging showed some HAUS2 positive puncta colocalizing or in close proximity to VPS35 positive endosomes (Fig. 5A). A similar pattern of co-localization was observed after transfection with GFP-HAUS2 (Supp. Fig. 6A). Moreover, live imaging of mature neurons expressing GFP-HAUS2 and mCherry-SNX1 validated a transient interaction of HAUS2 with a small subset of ESCPE1 positive endosomes, consistent with the dynamic interaction observed in HeLa cells (Fig. 5B, Supp. Fig. 6B).

**Figure 6.**
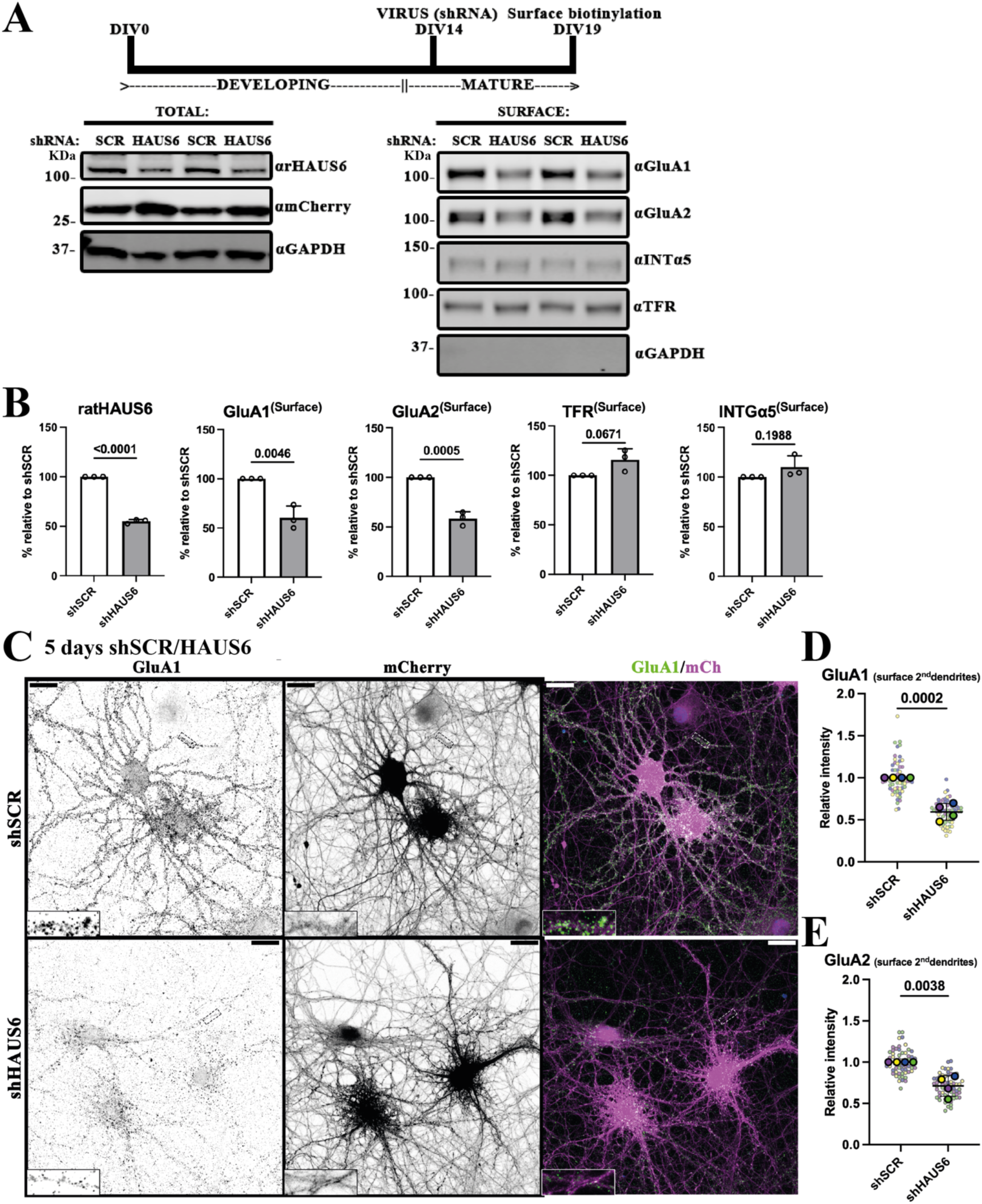
Suppression of *HAUS6* in rat mature neurons affects trafficking of AMPA receptors GluA1/2 to the PM. **(A)** Surface biotinylation experiment on primary cultures of mature rat cortical neurons at DIV19 after 5 days of lentiviral transduction for shRNA-based suppression with control shSCR or shHAUS6. In the top, schematic representation of experimental pipeline. Note that lentiviral particles were added days after neuronal developing stage. **(B)** Quantitation and statistical analysis of band intensity for the indicated proteins at total (HAUS6) and surface fractions (GluA1, GluA2, TFR and INTGα5) from A. n = 3 independent experiments, two-sided t test analysis, data presented as mean values relative to shSCR and error bars represent SD. **(C)** Confocal images of primary cultures of mature rat hippocampal neurons at DIV19 showing surface fraction of AMPA receptors after 5 days of lentiviral transduction for shRNA-based suppression with control shSCR or shHAUS6. Insets at left bottom corner of the images are 4x magnifications of secondary dendrites. Scale bar, 20 μm. (**D)** Quantitation and statistical analysis of GluA1 intensity at secondary dendrites from C following procedures described in materials and methods section. n = 4 independent experiments, two-sided t test analysis, data presented as mean values relative to shSCR and error bars represent SD. (**E)** Quantitation and statistical analysis of GluA2 intensity at secondary dendrites from Supp. Fig. 7A. n = 4 independent experiments, two-sided t test analysis, data presented as mean values relative to shSCR and error bars represent SD. See extended information at Supp. Fig. 7.

Finally, we analyzed the effect of *HAUS6* suppression on the SNX27-Retromer-dependent endosomal sorting of the GluA1 and GluA2 subunits of AMPA receptors (McMillan et al., 2021). We lentivirally transduced primary cultures of rat cortical neurons with rat *HAUS6* shRNA or a control shSCR. After 5 days of suppression, where HAUS6 levels were ∼50% reduced, we performed unbiased surface biotinylation (Figure 6A, B). Levels of GluA1 and GluA2 at the cell surface were reduced compared to the shSCR. Importantly, the levels of the SNX17-Retriever dependent cargo Integrin-α5, or the transferrin receptor (TFR), remained unaltered as previously shown when suppressing *VPS35* and the *SNX27* cargo adaptor (Tian et al., 2015; McMillan et al., 2021), consistent with this selective phenotype not arising from a global perturbation in the microtubule cytoskeletal network. Finally, suppression of *HAUS6* in hippocampal neurons, revealed a significant reduction in GluA1 and GluA2 surface signal of secondary dendrites (Fig. 6C-E, Supp. Fig. 7). Collectively, these data connect the augmin complex with SNX27-Retromer and ESCPE-1 mediated endosomal sorting and recycling of AMPA receptors and are suggestive of a coordinated regulation of microtubule dynamics alongside sequence-dependent cargo recycling.

**Figure 7.**
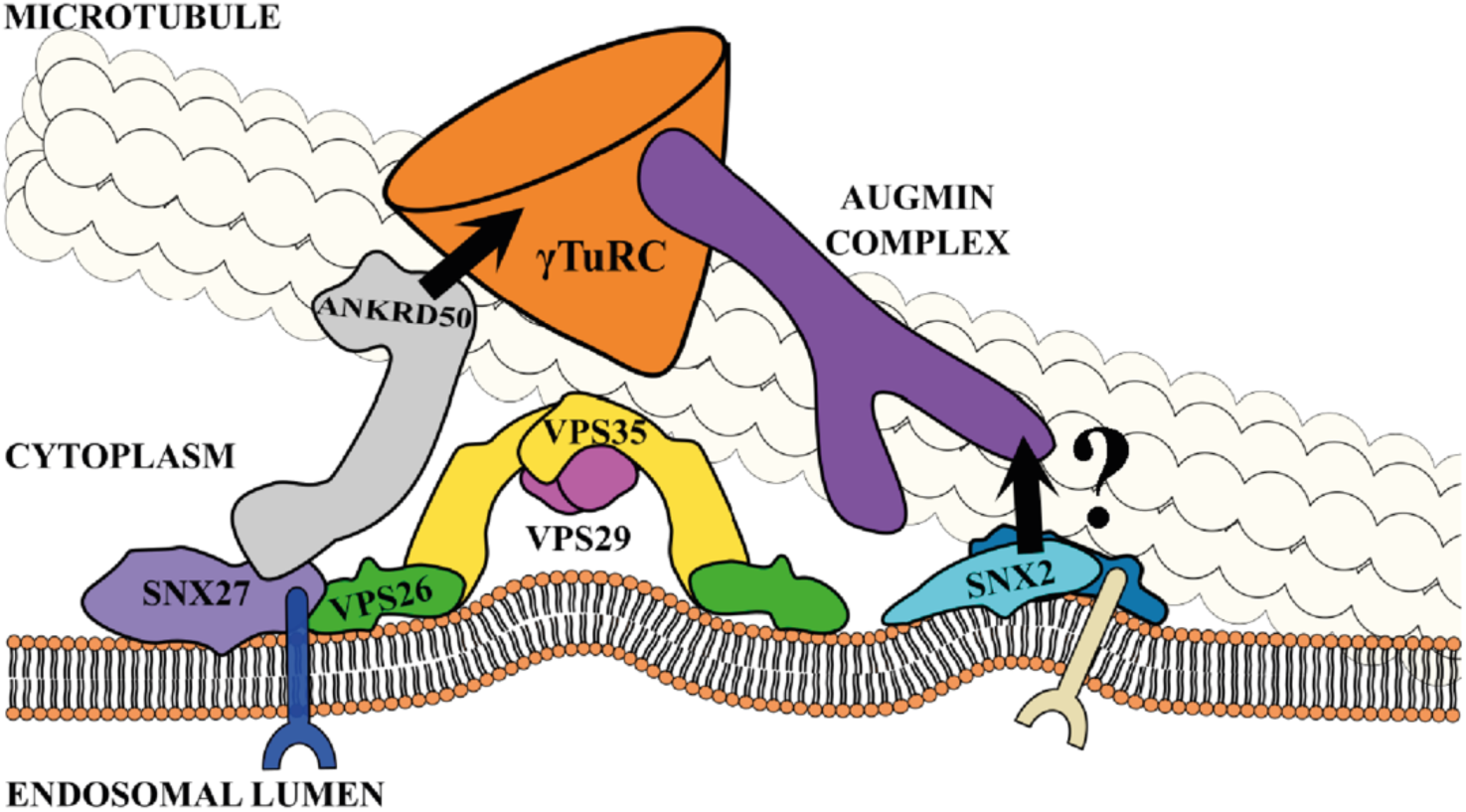
Scheme showing proposed interactions of γTuRC-augmin microtubule nucleator with the retrieval subdomain. SNX27 cargo adaptor in coordination with Retromer complex recognize specific sets of protein cargos to retrieve them from degradation by interacting with amino acid motives at their cytosolic tails (Temkin et al., 2011; Steinberg et al., 2013). In parallel, heterodimers of ESCPE-1 complex formed by SNX-BAR proteins SNX1/2 and SNX5/6 (only SNX2 shown for clarity) recognize different motives at the cytosolic tails retrieving additional cargoes from degradation (Carlton et al., 2004; Kovtun et al., 2018; Simonetti et al., 2019; Leneva et al., 2021; Lopez-Robles et al., 2023). In addition to this sequence-mediated cargo recognition both complexes interact with the γTuRC-augmin microtubule nucleator axis. SNX27-Retromer, through the ANKRD50 scaffold protein, directly interacts with the γTuRC (McGough et al., 2014; Kvainickas et al., 2017), while SNX2-formed ESCPE-1 complex interacts with augmin complex in a more transient or indirect manner.

## DISCUSSION

Here we identify the augmin complex as a transient visitor to the Retromer-demarcated endosomal retrieval subdomain. Proximity proteomics placed the augmin head subunits close to membrane-associated Retromer (Anton-Plagaro et al., 2025), and interactome analysis revealed a selective association between HAUS8 and the ESCPE-1 subunit SNX2. In HeLa cells and mature neurons, augmin associates briefly with a small subpopulation of Retromer- and ESCPE-1-positive endosomes, and partial suppression of HAUS6 perturbs the endosomal sorting of the SNX27-Retromer cargoes GLUT1 and the AMPA receptor subunits GluA1 and GluA2, while sparing integrin-α5 and the transferrin receptor. Together, these data reveal an unanticipated link between the microtubule-branching machinery and sequence-dependent cargo recycling.

The association of augmin with ESCPE-1 shows a paralogue selectivity. Although SNX1 and SNX2 are often considered functionally redundant, HAUS8 associated preferentially with SNX2, with only a weak association detected for SNX1. The minimal region required mapped to the SNX2 AH-BAR domain, and the enhanced association observed with the ΔNt mutant, which retains endosomal localization, suggests that augmin may preferentially engage membrane-associated SNX2. We were, however, unable to define an interaction interface, and structural modelling did not predict a direct SNX2–HAUS8 contact (Supp. Fig. 8). The association may therefore be indirect, or depend on multiple low-affinity contacts, potentially within the membrane-assembled ESCPE-1 coat, rather than on a single clearly definable interface. In this regard, the association of augmin subunits with ANKRD50 (Fig. 2C), a SNX27-Retromer accessory protein that also binds the γ-TuRC (McGough et al., 2014; Kvainickas et al., 2017), raises the possibility that a network of weak contacts couples the retrieval subdomain to the microtubule nucleation machinery.

The association of augmin with endosomes is transient and restricted to a small fraction of the endosomal population, which may explain why it has not been described previously. Live imaging revealed two behaviours: recruitment of HAUS2 onto ESCPE-1-positive endosomes, and docking of ESCPE-1-positive endosomes onto pre-existing HAUS2 structures. These observations are compatible with at least two non-exclusive models. In the first, augmin is recruited to the retrieval subdomain to position the γ-TuRC and nucleate branched microtubules locally, consistent with reports that endosomes can act as sites of non-centrosomal microtubule nucleation, including in dendrites (Hehnly and Doxsey, 2014; Liang et al., 2020; Weiner et al., 2020). In the second, augmin associated with existing microtubules provides sites that capture or position endosomes or nascent carriers. Our data do not distinguish between these possibilities; we have not directly visualized microtubule nucleation from augmin-positive endosomes, and doing so, for example by imaging EB comets and γ-tubulin at these sites, will be an important next step.

Assigning an endosomal function to augmin is complicated by its essential roles in spindle assembly (Goshima et al., 2008; Zhu et al., 2008; Uehara et al., 2009) and neuronal development (Sánchez-Huertas et al., 2016; Cunha-Ferreira et al., 2018). We therefore used acute, partial suppression of *HAUS6* in HeLa cells and suppression in mature, post-mitotic neurons. In HeLa cells the effect on GLUT1 distribution was modest. In cortical neurons, however, *HAUS6* suppression produced a marked reduction in cell-surface GluA1 and GluA2, which was confirmed by surface labelling of hippocampal dendrites. The selectivity of this phenotype, with surface integrin-α5 and transferrin receptor unaltered, mirrors that observed upon loss of VPS35 or SNX27 (Tian et al., 2015; McMillan et al., 2021) and argues against a global disruption of the microtubule cytoskeleton or of membrane trafficking. Nevertheless, we cannot exclude that augmin suppression alters dendritic microtubule organization more broadly and thereby affects AMPA receptor delivery indirectly. Establishing that the endosome-associated pool of augmin is responsible will require separation-of-function mutants that disrupt the association with SNX2 without affecting microtubule branching.

The retrieval subdomain is already known to engage the cytoskeleton through WASH-driven branched actin and through the association of SNX-BAR proteins with dynein–dynactin and kinesin motors, and the WASH complex itself associates with γ-tubulin and dynactin (Gomez and Billadeau, 2009; Monfregola et al., 2010; Fokin et al., 2021). Our data add the augmin complex, and potentially through ANKRD50 the γ-TuRC, to this network (Figure 7). We propose, as a working hypothesis, that transient engagement of augmin with ESCPE-1-decorated retrieval subdomains generates or organizes local microtubules that support the biogenesis and/or transport of cargo-enriched recycling carriers. Testing this model will require direct visualization of microtubule nucleation at these sites, definition of the molecular basis of the SNX2–augmin association, and determination of whether augmin acts during carrier formation or subsequent transport.

## MATERIALS AND METHODS

### Antibodies

Primary antibodies: β-Actin (Sigma-Aldrich, A1978; 1:5000 WB, 1:1000 IF), GAPDH (Sigma-Aldrich, G9545; 1:5000 WB), GAPDH (Sigma-Aldrich, G8795; 1:5000 WB), GFP (Roche; 11814460001; clones 7.1/13.1; 1:1000 WB), GFP (Abcam, Ab13970; 1:800 IF), mCherry/RFP (Abcam, 167453; 1:1000 WB), mCherry (Invitrogen, M11217; 1:800 IF), GLUT1 (Abcam; ab115730; 1:1000 WB; 1:400 IF), LAMP1 (Developmental Studies Hybridoma Bank; AB_2296838; clone H4A3; 1:400 IF), VPS35 (Abcam, ab97545; 1:1000 WB, 1:400 IF), VPS35 (Antibodies.com, A83699; 1:400 IF), VPS26 (Abcam, ab23892; 1:1000 WB), VPS26C (Sigma-Aldrich, ABN87; 1:1000 WB), SNX1 (BD Transduction Lab, 611482; 1:1000 WB, 1:200 IF), SNX1 (Proteintech, 10304-1-AP; 1:200 IF), SNX2 (BD Transduction Lab, 611308; 1:1000 WB), SNX5 (Abcam, ab180520; 1:1000 WB), SNX6 (Santa Cruz, sc-365965; 1:1000 WB), SNX17 (Proteintech, 10275-1-AP; 1:1000 WB), SNX27 (Proteintech, 16329-1-AP; 1:1000 WB), Integrin-α5 (Abcam, ab150361; 1:1000 WB, 1;200 IF), HAUS2 (ThermoFisher, PA5-31258; 1:500 WB, 1:100 IF), HAUS6 (Proteintech, 16933-1-AP; 1:1000 WB), mouse/rat HAUS6 (Antibodies.com, A17050-10; 1:500 WB), HAUS8 (Abcam, ab95970; 1:250 WB), Tubulin-β (Sigma-Aldrich, T5201; 1:5000 WB, 1:1000 IF), Tubulin-γ (Proteintech, 66320-1-1G; 1:1000 WB), Tubulin-β3 (Tubulin neuron specific, Sigma-Aldrich, T8578; 1:1000 IF), TUBGCP3 (Proteintech, 15719-1-AP; 1:1000 WB), ANKRD50 (Abcam, ab108219; 1:2000 WB), TFR (Santa Cruz, sc-65882; 1:1000 WB), GluA1/GluR1 (Sigma-Aldrich, MAB2263; 1:1000 WB, 1:100 IF), GluA2/GluR2 (Sigma-Aldrich, MAB397; 1:1000 WB, 1:100 IF). Secondary antibodies for WB: 680nm and 800nm donkey anti-mouse and anti-rabbit fluorescent secondary antibodies (Invitrogen, A-21057, A3275; 1:20,000). Secondary antibodies for IF: 405nm, 488nm, 568nm and 647nm AlexaFluor-labelled anti-mouse, anti-rabbit or anti-goat (Invitrogen; 1:400).

### Plasmids and molecular cloning

cDNA codifying for the proteins expressed were cloned into pEGFP/mCherry-C1/N1 transient vectors or pLVX/pXLG lentiviral vectors by restriction enzyme digestion and ligation or Gibson Assembly reaction. CRISPR-Cas9 gRNAs were designed as a couple of opposing DNA primers which were phosphorylated, annealed and cloned into pSpCas9(BB)-2A-Puro (pX459) BbsI digested. For cloning of shRNAs, two DNA primers encoding for the shRNA were annealed generating a double-stranded DNA insert with sticky overhangs that was ligated into H1 promoter-containing pSUPER-neo-GFP plasmid digested with BglII/XhoI. Cassette with H1 promoter followed by the shRNA was then subcloned into pXLG vector for lentiviral production. Resulting plasmids were transformed in XL1-Blue (Agilent) or NEB 5-alpha HE (NEB) *E. coli* strains and grown on selecting media, purified and validated by sanger sequencing. gRNAs and shRNAs sequences are shown in Table S1 and S2. Initial pEGFP-C1 plasmids containing HAUS proteins cDNAs were a gift from Laurence Pelletier.

### Cell culture, transfection and lentiviral production

HeLa and HEK293T cell lines were sourced from ATCC. Authentication was from the ATCC and additionally, HeLa line was authenticated by Eurofins services. Cells were grown in DMEM (Sigma-Aldrich) supplemented with 10% (v/v) FCS (Sigma-Aldrich) and penicillin/streptomycin (Gibco, USA) and grown in humidified incubators at 37°C, 5 % CO2. FuGENE HD (Promega, USA) or Lipofectamine LTX (Invitrogen) were used for transient transfection of DNA according to the manufacturer’s instructions. Alternatively, for immunoprecipitation or viral production, cells were transfected with polyethylenimine (PEI) (Sigma-Aldrich) in 3:1 PEI:DNA ratio.

For the generation of CRISPR-Cas9 KO HeLa cells, cells were transfected with pX459 plasmid coding for the gRNA against the gene of interest as well the puromycin resistance. One day after transfection, cells were subjected to puromycin selection for 24 hours. Mixed population was imaged after 7-9 days from transfection.

For transient GFP/mCherry-based immunoprecipitations, HEK293T cells in 15 cm plates at 70% confluency were transfected with 15μg DNA GFP/mCherry plasmids using PEI procedure, and after 24 hs, cultures were lysed for protein purification. When co-transfecting with GFP and mCherry plasmids, we used 15μg of each plasmid together with double PEI. For lentiviral production, HEK293T cells in 15cm plates at 70% confluency were co-transfected with the pLVX/pXLG and the helper plasmids PAX2 and pMDG2 using PEI. After 4 hs incubation the media was replaced and 48 hs after transfection the media containing the virus was harvested, spun down and filtered through 0.45 µm filters before being aliquoted and stored at -70°C.

Primary neuronal cultures were prepared from embryonic day E18 Wistar rat brains as previously described (Martin and Henley, 2004). In brief, dissociated cortical cells were grown in six well dishes (500,000 cells/well), and hippocampal cells on 22 mm glass coverslips (125,000 cells/coverslip) coated with poly-L-lysine (Sigma-Aldrich, P2636) in 2 ml plating medium (Neurobasal medium (Gibco, 21103–049) supplemented with 5% horse serum (H1270), 2% B27 (Gibco, 17504–044) and 1% Glutamax (35050–038)) which was exchanged for 2 ml feeding medium 2 hs after plating (Neurobasal medium (Gibco, 21103–049), 2% B27 (Gibco, 17504–044), and 0.4% Glutamax (Gibco, 35050–038)). Cells were then fed with an additional 1ml of feeding medium 7 days after plating.

Transfection of hippocampal neurons was done at DIV11 using Lipofectamine 2000 (Invitrogen) as described in (Bodzeta et al., 2022). In brief, 3μg of plasmid DNA and 4.9μl of Lipofectamine were mixed in 400μl of Neurobasal medium and incubated for 15 min. The original conditioned media of a 35mm neuronal dish was collected and replaced by 1.6ml of incubating medium (feeding and Neurobasal medium in volume ratio 4:1). Then, DNA-Lipofectamine mixture was added to the neurons and after 1-2 hs incubation, cells were washed with 2ml of Neurobasal medium, and the conditioned media was replaced. Neurons were fixed or imaged after 24-48 hs.

### Immunoprecipitation and quantitative western blot analysis

For every kind of protein extraction, buffers were pre-chilled, and cells and samples placed on ice. For basic western blot (WB), cells were lysed in phosphate buffered saline (PBS) with 1% (v/v) Triton X-100 and protease inhibitors (Thermo Fisher, A32955). The protein concentration was determined with a bicinchoninic acid (BCA) assay kit (Thermo Fisher, 23225) and equal amounts were denaturised (LDS Sample buffer (Thermo Fisher, NP0008), 3% β-mercaptoethanol (Sigma-Aldrich, M6250), 10 min at 95°C) and resolved by SDS-PAGE on NuPAGE 4-12% precast gels (Invitrogen, NP0336BOX). Protein samples were then transferred onto methanol-activated polyvinylidene fluoride (PVDF) membrane (Immobilon-FL membrane, pore size 0.45μm; Millipore, IPFL00010). Membrane was blocked, then sequentially labelled with primary and secondary antibodies. Fluorescence detected by scanning with a LI-COR Odyssey scanner and Image Studio analysis software (LI-COR Biosciences). Typically, we performed WB in where a single blot is simultaneously probed with antibodies against 2 proteins of interest (distinct antibody species) followed by visualization with the corresponding secondary antibodies conjugated to distinct spectral dyes.

For GFP/mCherry-based immunoprecipitations (IP), cells were lysed in IP buffer (50 mM Tris-HCl, 0.5% (v/v) NP-40, and protease inhibitors) and centrifuged 10 min at 16.000xg. An aliquot of the cleared lysate was retained to represent the whole cell fraction and the rest added to pre-washed (in IP buffer) GFP/mCherry-trap beads (ChromoTek, gta-20/rta-20) for rocking 1 h at 4°C. After, beads were washed 3 times with IP buffer by rounds of re-suspension and pelleting. Finally, buffer was removed, and beads were then either stored at -20°C or processed for SDS-PAGE analysis. For proteomic analysis, detergent in final washes was sequentially removed, and samples processed immediately.

### Surface biotinylation in neurons

All steps were carried out on ice to prevent surface protein internalization. Membrane impermeable Sulfo-NHS-SS-Biotin (Thermo Fisher, 21331) was dissolved at a final concentration of 0.2mg/ml in PBS adjusted to pH 7.8. Neurons were washed twice in regular PBS before being incubated with Sulfo-NHS-SS-Biotin for 15 min. Later, neurons were washed in PBS before being quenched (50mM Tris-HCl, 100mM NaCl, pH 7.5) for 10 min. Then, cells were lysed in PBS, 2% Triton X-100 plus protease inhibitor cocktail (Thermo Fisher, A32955). Lysates were centrifuged 10 min at 16.000xg and the supernatants were collected. The protein concentration was determined by BCA. An aliquot of the cleared lysate was retained to represent the whole cell fraction and the rest added to pre-washed (in PBS plus 1% Triton) streptavidin sepharose beads for rocking 1 h at 4°C. Afterwards, beads were sequentially washed by re-suspension and pelleting: once in PBS plus 1% Triton, once in PBS plus 1% Triton plus 1M NaCl and once in PBS. Finally, whole cell fractions and beads were either stored at -20°C or denaturized (LDS Sample buffer, 3% β-mercaptoethanol, 20mM DTT, 2mM biotin, 10 min at 95°C) and resolved by SDS-PAGE.

### Immunofluorescence Microscopy and Analysis

HeLa cells were seeded onto 13 mm coverslips. DMEM was removed, followed by two washes with PBS, then cells were fixed in 4% (v/v) paraformaldehyde (PFA) (Pierce, 28906) in PBS for 20 min. Cells were permeabilized in 0.1% (w/v) saponin (Sigma-Aldrich, 47036) for 5 minutes followed by blocking with 1% (w/v) BSA (Sigma, 05482) in PBS for 30 min. Coverslips were stained with primary antibodies for 1 h followed by secondary antibodies for 30 minutes, then mounted onto glass microscope slides with Fluoromount-G (Invitrogen, 00-4958-02).

Hippocampal neurons were fixed in 4% PFA and 4% sucrose in PBS for 15 min at RT before being quenched in 100 mM glycine (Fisher Scientific, G/0800/60). Then, cells were permeabilized and blocked in 0.1% Triton X-100 plus 2% BSA (05482, Sigma) for 15 min at RT followed by incubation for 1-2 hs at RT with primary antibodies and 1 h with secondary antibodies, and finally mounted onto glass microscope slides with Fluoromount-G.

For surface expression of AMPA receptors, hippocampal neurons were incubated with GluA1/2 antibodies that recognize the N-terminal epitope for 15 min at 37 °C. Neurons were then fixed in 4% PFA and 4% sucrose in PBS for 15 min at RT before being quenched in 100 mM glycine. Then, cells were permeabilized and blocked in 0.1% Triton X-100 plus 2% BSA for 15 min at RT followed by incubation for 1 h with secondary antibodies and finally mounted.

Confocal microscope images were taken on a Leica SP5-II confocal laser scanning microscope attached to a Leica DMI 6000 inverted epifluorescence microscope or a Leica SP8 confocal laser scanning microscope attached to a Leica DM l8 inverted epifluorescence microscope (Leica Microsystems), with a 63x UV oil immersion lens, numerical aperture 1.4 (Leica Microsystems, 506192). Colocalization analysis was performed using Volocity 6.3 software (PerkinElmer) with automatic Costes-background thresholding. For GluA1/2 intensity analysis, ImageJ-FIJI software (NIH) was used to generate the maximum intensity projections of a 3 µm z-stack. Then, per single neuron, the average intensity was measured on 3 rectangular segments of 10 µm length at different secondary dendrites, and the cell average was obtained.

### Live Cell Imaging

HeLa cells seeded on glass-bottom 35 mm dishes with DMEM media were imaged on an IXplore SpinSR system (Olympus) consisting of an IX83 microscope frame with a CO2 and temperature chamber (Olympus), SoRa W1 twin cam spinning disk unit (Yokogawa) and two back thinned Fusion BT sCMOS cameras (Hamamatsu). A 488nm or 561nm laser provided excitation for the green and red channel respectively. The SoRa disk with additional 3.2x magnification changer was used for imaging with excitation light focused to the sample using a 60x/1.4NA oil immersion lens. The system operated in simultaneous twin cam mode and the desired fluorescence was selected through use of either a 525/50nm or 617/73nm bandpass filter for the green or red channel respectively. For quantitation of duration of colocalizing trajectories of mCherry-SNX1 covered endosomes and GFP-HAUS2 dots we followed the next pipeline. Images acquired with stream mode at 350 ms per frame (both channels acquired simultaneously) were corrected for photobleaching using ImageJ Bleach Correction Histogram Matching option. Only trajectories where both structures colocalized or moved together in close proximity for 6 or more frames were manually collected, allowing for 1 gap due to the high mobility of both structures (only 1 gap along the whole trajectory was allowed for short colocalizing trajectories – 6-12 frames –).

For live imaging of hippocampal neurons, cells were seeded as previously described, but on glass-bottom 35 mm dishes coated with poly-L-lysine. Just before imaging, conditioned medium was replaced by modified Tyrode’s solution (25mM HEPES buffer pH 7.4, 119mM, 2.4mM KCl, 2mM CaCl_2_, 2mM MgCl_2_, 30mM glucose). Neurons were imaged in the same IXplore SpinSR system.

### TMT Labelling and High pH reversed-phase chromatography

Proteomic experiments were performed with isobaric tandem mass tagging (TMT) coupled to nanoscale liquid chromatography joined to quantitative tandem mass spectrometry (nano-LC-MS/MS). Bead samples were immediately reduced with 10mM TCEP (55°C for 1 h), alkylated with 18.75mM iodoacetamide (room temperature for 30 min) and then digested from the beads with trypsin (2.5μg trypsin; 37°C, overnight). After the digestion, the resulting peptides were labelled with TMT plex reagents according to the manufacturer’s protocol (Thermo Fisher). The samples were pooled and evaporated to dryness, resuspended in 5% formic acid and next desalted using a SepPak cartridge according to the manufacturer’s instructions (Waters^TM^). Eluate from the SepPak cartridge was again evaporated to dryness and resuspended in buffer A (20mM NH₄OH, pH 10) before to be fractionated by high pH reversed-phase chromatography using an Ultimate 3000 liquid chromatography system (Thermo Fisher). Shortly, the sample was loaded onto an XBridge BEH C18 Column (130 Å, 3.5 μm, 2.1 mm X 150 mm, Waters^TM^) in buffer A and the peptides were eluted with an increasing gradient of buffer B (20mM Ammonium Hydroxide in acetonitrile, pH 10) from 0-95% over 60 min. 5 fractions were generated, evaporated to dryness and finally resuspended in 1% formic acid to get them ready for analysis by nano-LC MSMS using an Orbitrap Fusion Tribrid mass spectrometer (Thermo Fisher).

### Nano-LC Mass Spectrometry

The resulting fractions were further fractionated with an Ultimate 3000 nano-LC system in line with an Orbitrap Fusion Tribrid mass spectrometer (Thermo Scientific). Concisely, peptides in 1% (vol/vol) formic acid were injected onto an Acclaim PepMap C18 nano-trap column (Thermo Scientific). After washing with 0.5% (v/v) acetonitrile and 0.1% (v/v) formic acid, peptides were resolved on a 250 mm × 75 μm Acclaim PepMap C18 reverse phase analytical column (Thermo Scientific) over a 150 min organic gradient, including 7 gradient segments (1-6% solvent B over 1 min, 6-15% B over 58 min, 15-32% B over 58 min, 32-40% B over 5 min, 40-90%B over 1 min, held at 90% B for 6 min and then reduced to 1% B over 1 min) at a flow rate of 300 n/min. Solvent A was 0.1% formic acid and Solvent B was aqueous 80% acetonitrile in 0.1% formic acid (v/v). Peptides were ionized by nano-electrospray ionization at 2.0kV using a stainless-steel emitter with an internal diameter of 30μm (Thermo Scientific) and a capillary temperature of 275°C. All spectra were acquired using an Orbitrap Fusion Tribrid mass spectrometer controlled by Xcalibur 3.0 software (Thermo Scientific) and operated in data dependent acquisition mode using an SPS-MS3 workflow. FTMS1 spectra were collected at a resolution of 120,000, with an automatic gain control (AGC) target of 200,000 and a maximum injection time of 50 ms. Precursors were filtered with an intensity threshold of 5,000, according to charge state (to include charge states 2-7) and with monoisotopic peak determination set to peptide. Formerly interrogated precursors were omitted using a dynamic window (60 s +/-10 ppm). The MS2 precursors were isolated with a quadrupole isolation window of 1.2 m/z. ITMS2 spectra were collected with an AGC target of 10,000, CID collision energy of 35% and max injection time of 70 ms. For FTMS3 analysis, the Orbitrap was operated at 50,000 resolution with an AGC target of 50,000 and a maximum injection time of 105 ms. Precursors were fragmented by high energy collision dissociation (HCD) at a normalized collision energy of 60% to ensure maximal TMT reporter ion yield. Synchronous Precursor Selection (SPS) was enabled to include up to 10 MS2 fragment ions in the FTMS3 scan.

### Statistics and bioinformatic analysis

Proteomic raw data files were processed and quantified using Proteome Discoverer software v2.1 (Thermo Scientific) with the SEQUEST HT algorithm and searching against the UniProt Human database (downloaded 2021-01-14; 178486 sequences). Peptide precursor mass tolerance was set at 10 ppm and MS/MS tolerance at 0.6 Da. Search criteria included oxidation of methionine (+15.995 Da), acetylation of the protein N-terminus (+42.011 Da) and Methionine loss plus acetylation of the protein N-terminus (-89.03 Da) as variable modifications and carbamidomethylation of cysteine (+57.021 Da) and the addition of the TMT mass tag (+229.163 Da) to peptide N-termini and lysine as fixed modifications. Searches were performed with full tryptic digestion and a maximum of 2 missed cleavages were allowed. The reverse database search option was enabled and all data was filtered to satisfy false discovery rate (FDR) of 5%. Where proteins were identified and quantified by an identical group of peptides as the master protein of their protein group, these are designated ‘candidate master proteins’. Next, we used the annotation metrics for candidate master proteins retrieved from Uniprot to select the best annotated protein which was then designated as master protein. This enables us to infer biological trends more effectively in the dataset without any loss in the quality of identification or quantification.

For statistical analysis of differential protein abundance between conditions, standard two-sided t-test analysis were used. Volcano plots were generated with VolcanoseR2 webapp (Goedhart & Luijsterburg, 2020) or GraphPad Prism 9 software (LaJolla, CA). Gene ontology analysis of the proteins identified was performed using Metascape 3.5 webapp (Zhou et al., 2019) and Cytoscape 3.9 software to represent pathway enrichment and protein-protein interaction (PPI) networks, using a hypergeometric test and Benjamini-Hochberg correction. Dot plot diagrams were generated using the platform prohits-viz.org (Knight et al., 2017) to better visualize the quantitative enrichment and statistical significance of each identified protein across all data sets. The mass spectrometry proteomics data is undergoing deposition to the ProteomeXchange Consortium via the PRIDE partner repository.

### Protein structural prediction, modelling and visualization

Protein models were generated using AlphaFold2 Multimer implemented in the Colabfold interface available on the Google Colab platform, or Alphafold3. In the case of Alphafold2 modelling experiment, ColabFold was executed using default settings, where multiple sequence alignments were generated with MMseqs2. All structural images were made with Pymol (Schrodinger, USA; https://pymol.org/2/).

### Statistics & Reproducibility

Statistics from western blots and confocal microscopy from a minimum of 3 independent experimental repeats was generated and represented using GraphPad Prism 9 software (LaJolla, CA). Graphs were plotted representing the mean value ± the standard deviation (SD) for each experimental condition. n represents the number of independent experimental repeats. Experiment-specific statistical details are included in the corresponding figure caption.

## Supporting information

Excel Spreadsheet GFP-HAUS Interactomes

## ACKNOWLEDGEMENTS

We thank the Wolfson Bioimaging Facility at the University of Bristol for their support. Work in the Cullen laboratory is supported by the Wellcome Trust (104568/Z/14/Z and 220260/Z/20/Z), the Medical Research Council (MR/L007363/1 and MR/P018807/1), the Lister Institute of Preventive Medicine, and the award of a Royal Society Noreen Murray Research Professorship to P.J.C. (RSRP/R1/211004). C.A.P was initially supported by Beca Fundación Ramón Areces Estudios Postdoctorales en el Extranjero.

## AUTHOR CONTRIBUTIONS

Biochemistry and cellular analysis: C.A.P. Proteomic analysis: P.A.L. and K.J.H. Manuscript Writing: 1^st^ draft C.A.P., with input from all authors thereafter: Provision of primary neuronal cultures: K.A.W. Initial Concept and Concept Development: C.A.P. Funding: C.A.P. and P.J.C.

## CONFLICTS OF INTEREST

The authors declare that they have no conflict of interest.

---

**Supplementary Figure 1.**
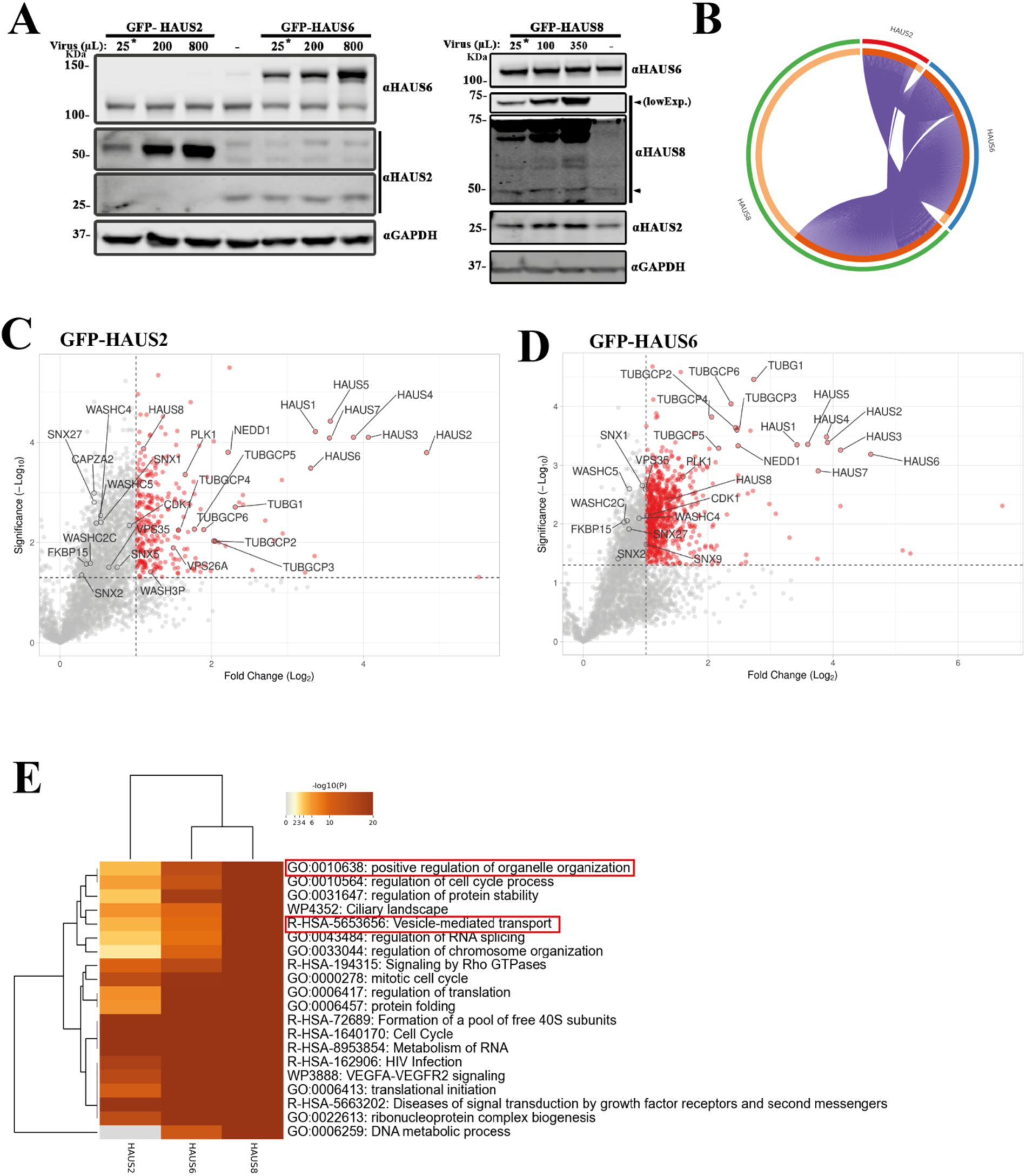
Interactome analysis of HAUS2, HAUS6 and HAUS8, extended information. **(A)** Western blot analysis showing viral titration and puromycin selection of HEK293T cells transduced with GFP-HAUS2/6/8. Asterisk indicates cell populations used for later studies. **(B)** Diagram showing proportion of shared proteins detected among the 3 interactomes. **(C** and **D)** Volcano plots representing the protein interactomes of GFP-HAUS2 and GFP-HAUS6. n=4 independent experiments, standard two-sided t-test analysis. X-axis denotes Fold Change (FC) in Log_2_ scale and Y-axis statistical significance in -Log_10_ scale format; for reference, 1.3 -Log_10_ is equal to 0.05 p-value. **(E)** Heat map representing the comparison of the main ‘gene ontology’ (GO) terms associated to each proximity proteome. The color gradient represents the enrichment significance for each GO term. Metascape website was used to generate the GO term graph using a hypergeometric test and Benjamini-Hochberg correction, pathway enrichment p-value is represented in -Log_10_ scale.

**Supplementary Figure 2.**
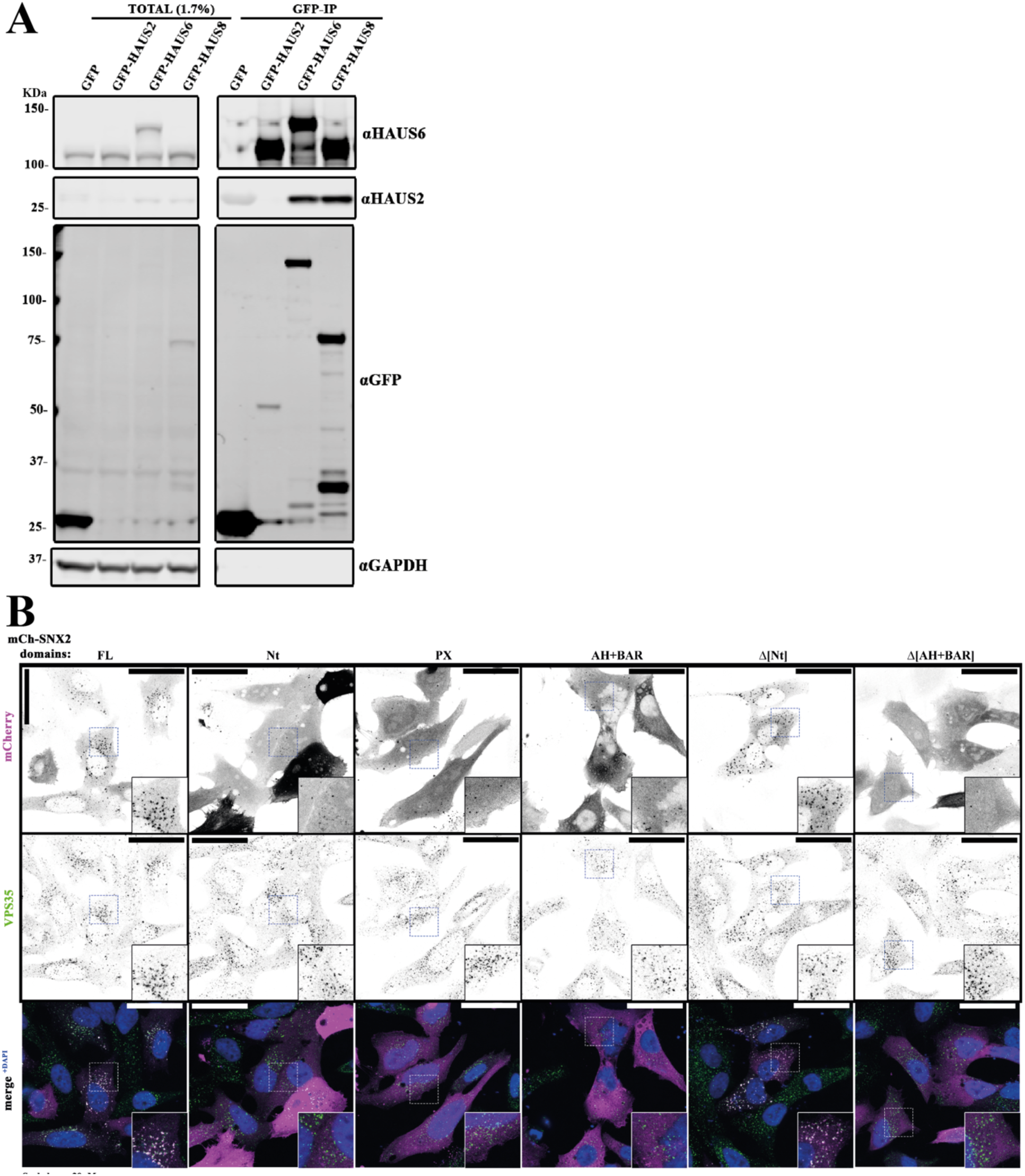
Extended information on proteins and domains implicated in augmin and γ-TuRC interaction with endosomal retrieval subdomain. (A) GFP-nanotrap immunoisolation of GFP-HAUS2, GFP-HAUS6 and GFP-HAUS8 after transfection in HEK293T. Representative blot from 2 independent experiments. (B) Confocal images of HeLa cells after 24 hours of transfection with mCherry-SNX2, full length and truncated fragments, from Fig. 2F-H showing distribution and degree of colocalization with Retromer decorated endosomes. Representative images from 3 independent experiments. Scale bar, 20 μm.

**Supplementary Figure 3.**
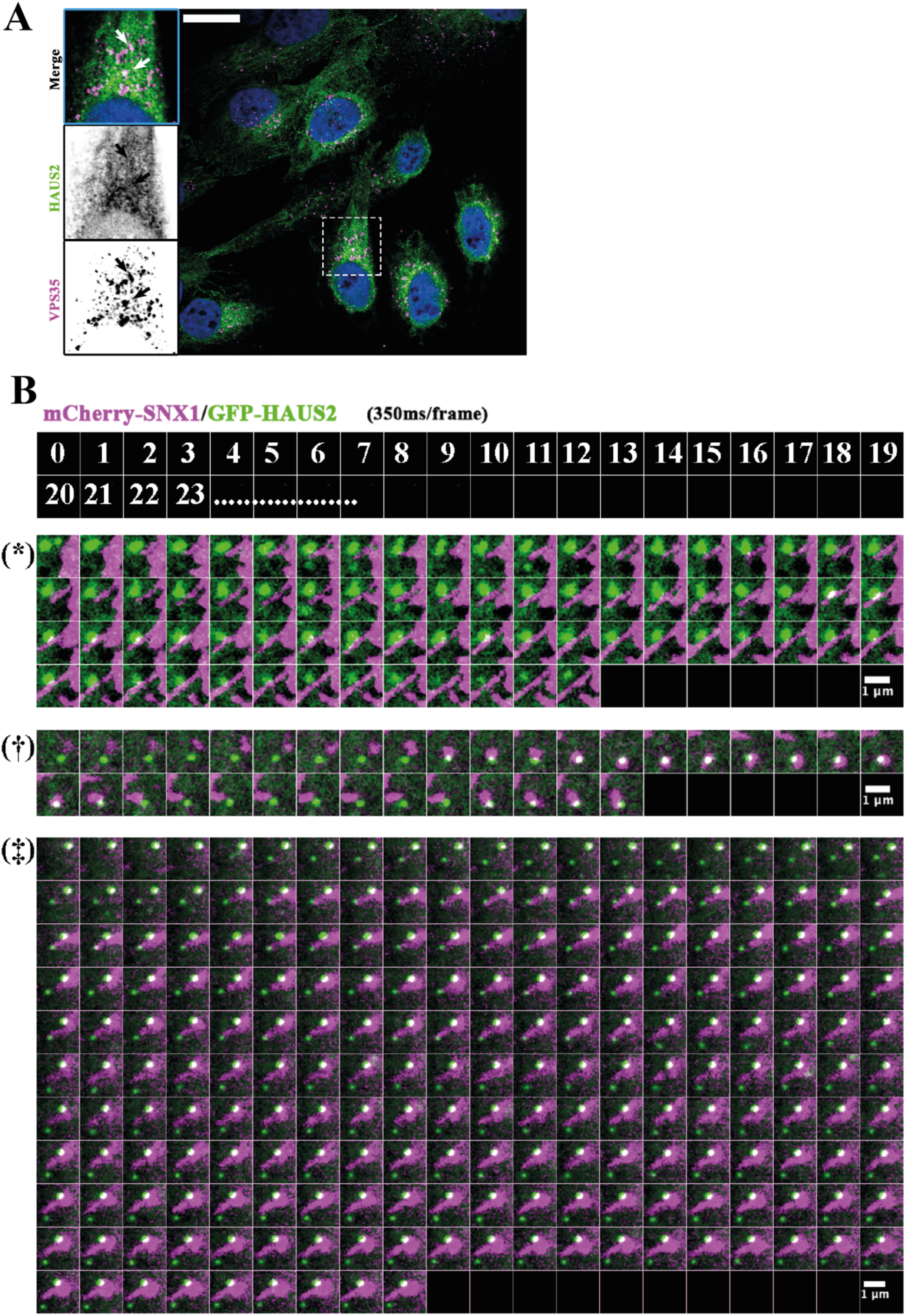
Extended information on microscopy showing recruitment of augmin complex over endosomal retrieval subdomain in HeLa cells. (A) Confocal images of HeLa cells to show endogenous distribution of augmin complex and Retromer. See the small degree of colocalization. Representative image from 2 independent experiments. Insets are 2x magnifications. Scale bar, 20 μm. (B) Additional examples of dynamic interaction between mCh-SNX1 tubular endosomes and GFP-HAUS2 dots in HeLa cells using dual camera Spinning disk SoRa system for live-cell imaging from Fig 3B-C. Top panel is the explanation of the sequential order of the images in the montages. See different patterns of interaction. Representative trajectories were selected from 3 independent experiments. Scale bar, 1 μm.

**Supplementary Figure 4.**
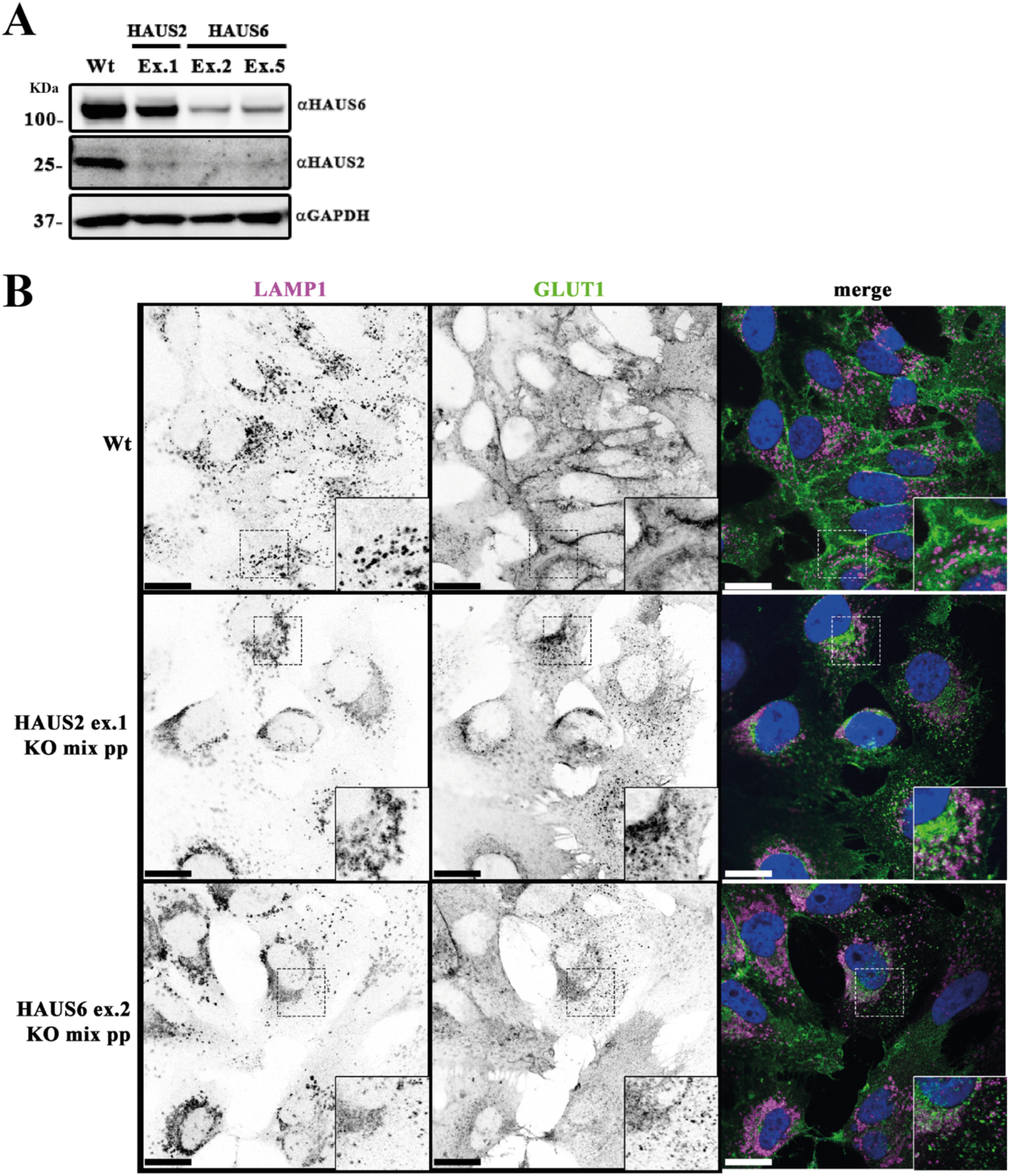
Effect of CRISPR KO of HAUS2 and HAUS6 in HeLa cells. (A) Western blot showing CRISPR KO of HAUS2 or HAUS6 in mixed population of HeLa cells. (B) Confocal images of HeLa cells showing GLUT1 and LAMP1 distribution after 4-8 days of CRISPR-Cas9 transfection for KO of HAUS2 or HAUS6. Representative images from 2 independent experiments. Insets are 2x magnifications. Scale bar, 20 μm.

**Supplementary Figure 5.**
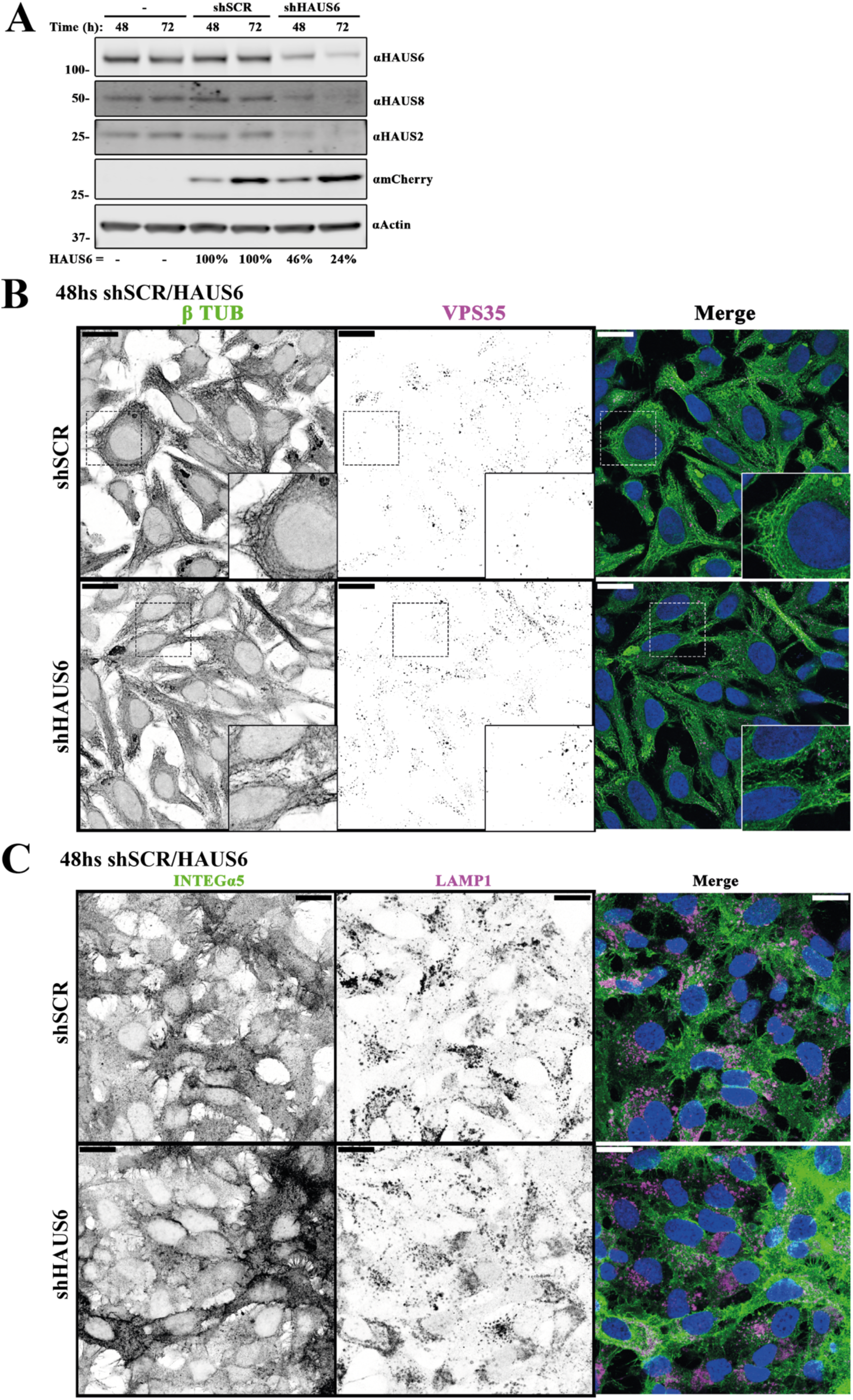
Extended information on acute and partial suppression of *HAUS6* in HeLa cells. **(A)** Western blot showing protein levels after 48-72 hours of HAUS6 suppression using lentiviral transduction to deliver control shSCR or shHAUS6. See a gradient reduction of HAUS6 levels, with a ∼50% reduction of HAUS6 at 48hs. This HAUS6 reduction is associated with HAUS2 and HAUS8 depletion, consistent with an augmin complex conformation stabilizing the individual protein turnover. **(B)** Confocal images of bTubulin and VPS35 Retromer subunit in HeLa cells after 48 hours of lentiviral transduction for shRNA-based suppression with control shSCR or shHAUS6. Insets are 2x magnifications. Scale bar, 20 μm. **(C)** Confocal images of SNX17-Retriever dependent cargo Integrin-α5 and late endosomal marker LAMP1 in HeLa cells after 48 hours of lentiviral transduction for shRNA-based suppression with control shSCR or shHAUS6. Insets are 2x magnifications. Scale bar, 20 μm. Representative images from 2 independent experiments.

**Supplementary Figure 6.**
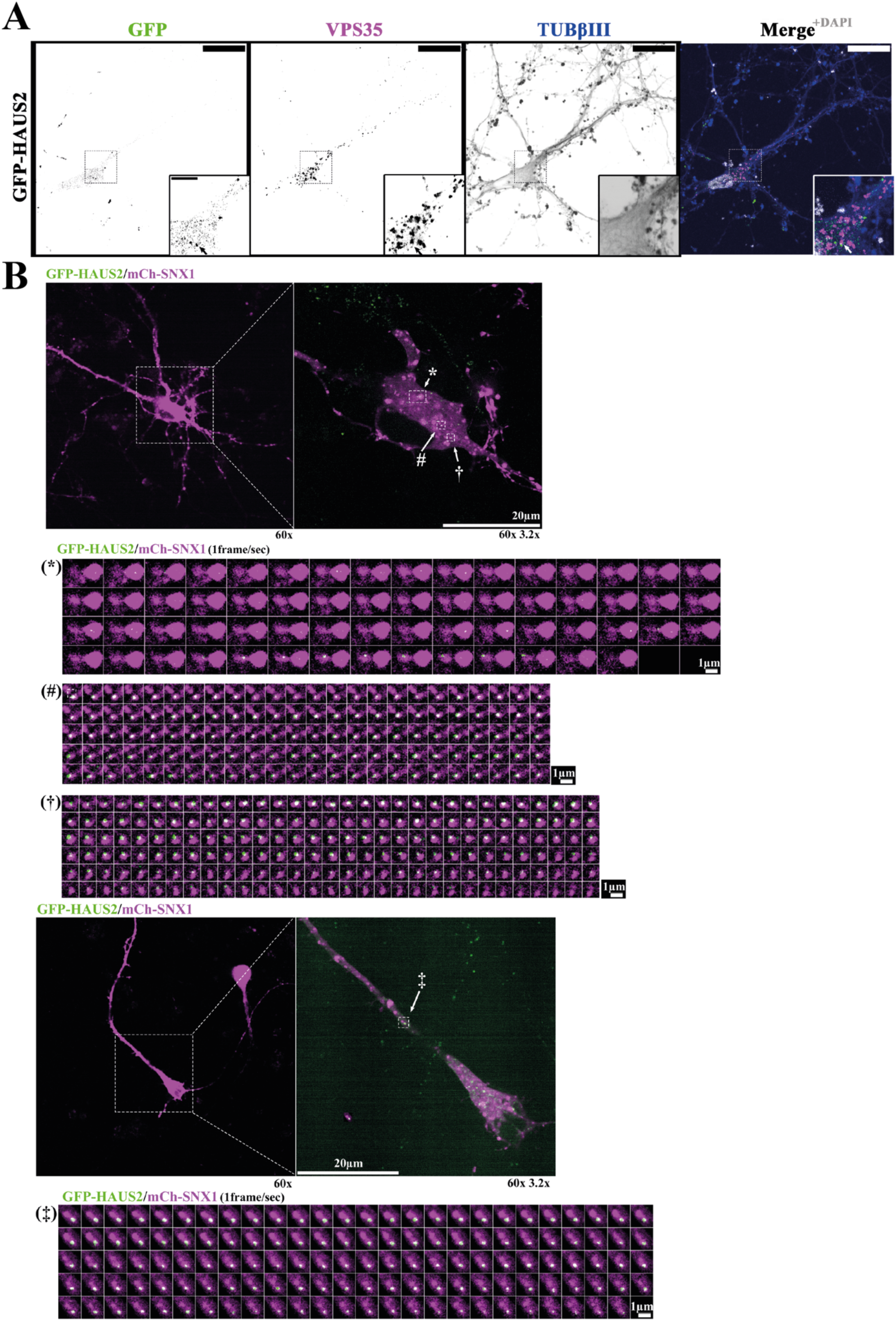
Extended information on microscopy showing recruitment of augmin complex over endosomal retrieval subdomain in rat mature neurons. (A) Confocal images of primary cultures of rat hippocampal neurons at DIV12-13 after 24-48 hours of transfection with GFP-HAUS2. See small proportion of HAUS2 positive dots colocalizing or in close proximity to Retromer positive endosomes. Representative images from 2 independent experiments. Insets are 2.5x magnifications. Scale bar, 20 μm. (B) Additional examples of dynamic interaction between mCh-SNX1 endosomes and GFP-HAUS2 punctae in primary cultures of rat hippocampal neurons using dual camera Spinning disk SoRa system for live-cell imaging from Fig. 5B. See different patterns of interaction. Representative trajectories were selected from 3 independent experiments. Scale bar at complete soma 20 μm, at montages 1 μm.

**Supplementary Figure 7.**
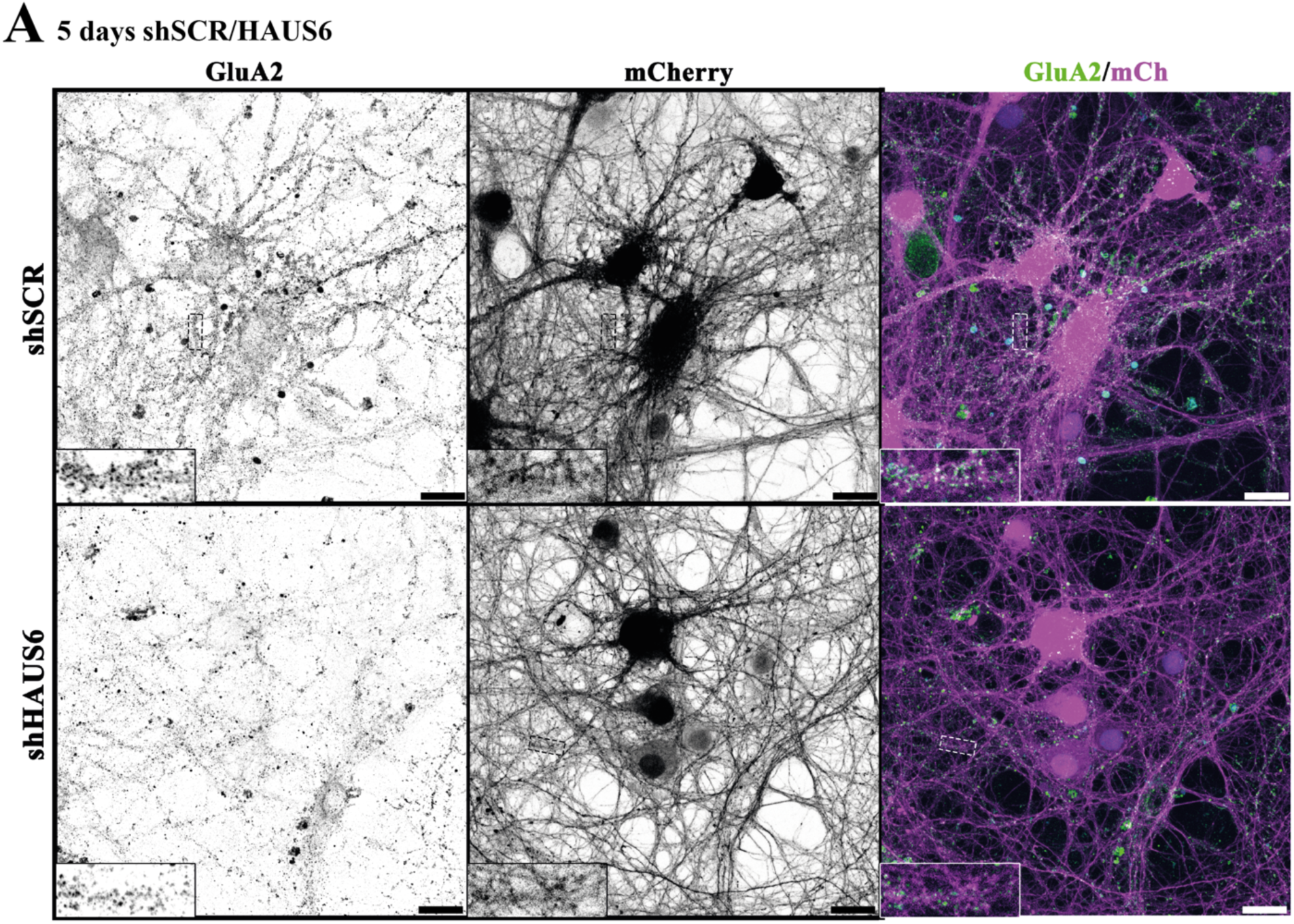
Extended information on suppression of *HAUS6* in rat mature neurons affects trafficking of AMPA receptors GluA1/2 to the PM. (A) Confocal images of primary cultures of mature rat hippocampal neurons at DIV19 showing surface fraction of AMPA receptor GluA2 after 5 days of lentiviral transduction for shRNA-based suppression with control shSCR or shHAUS6. Insets at left bottom corner of the images are 4x magnifications of secondary dendrites. Scale bar, 20 μm. Quantitation of the experiment in Fig. 6E.

**Supplementary Figure 8.**
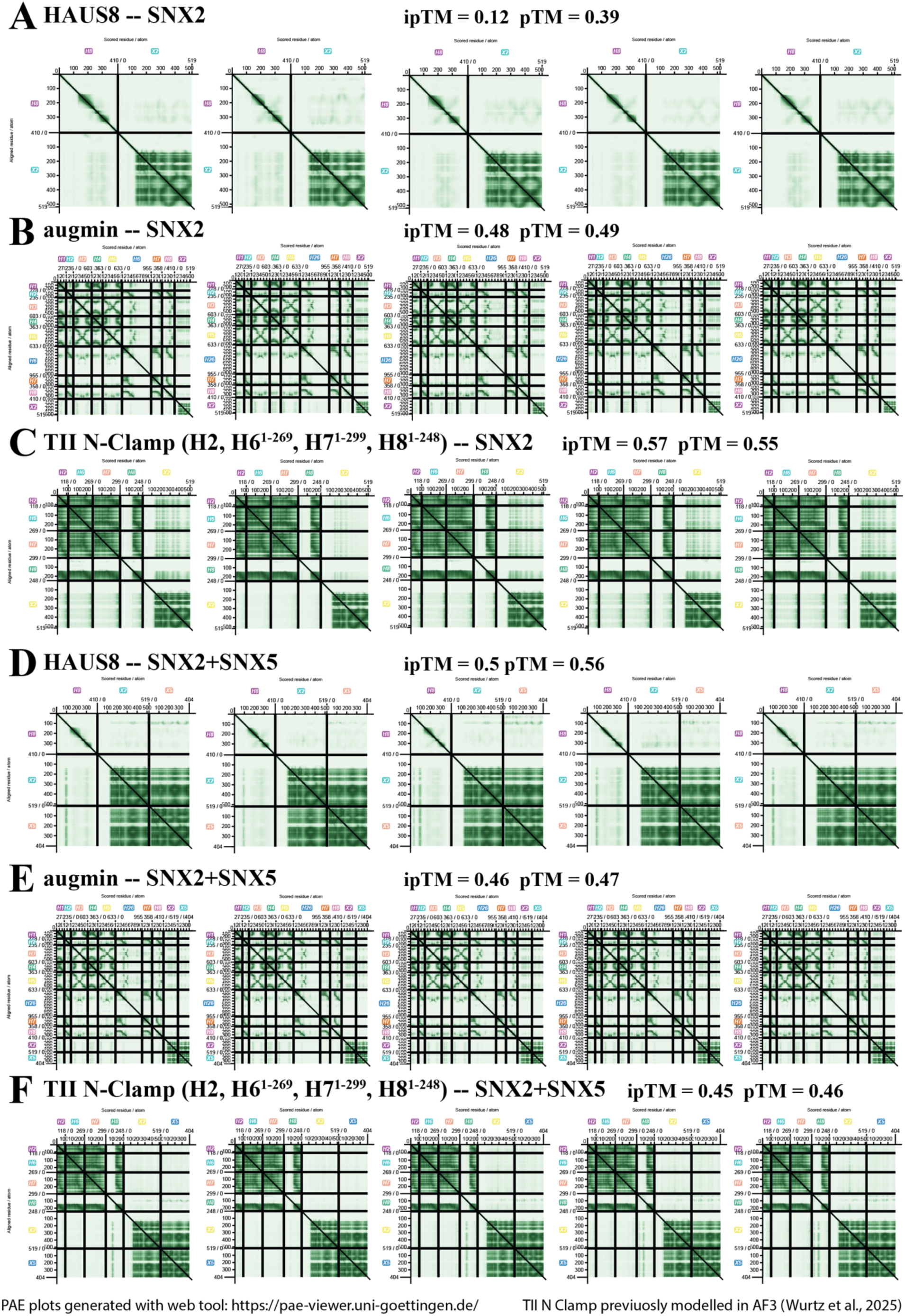
Structural modelling with AlphaFold3 does not generate confident models of interaction between SNX2 and HAUS8, individually or in complexes. (A) PAE plots and ipTM and pTM scores from HAUS8 – SNX2 AlphaFold3 model. (B) PAE plots and ipTM and pTM scores from augmin – SNX2 AlphaFold3 model. (C) PAE plots and ipTM and pTM scores from augmin TII N-clamp – SNX2 AlphaFold3 model (Würtz et al., 2025). (D) PAE plots and ipTM and pTM scores from HAUS8 – SNX2+SNX5 AlphaFold3 model. (E) PAE plots and ipTM and pTM scores from augmin – SNX2+SNX5 AlphaFold3 model. (F) PAE plots and ipTM and pTM scores from augmin TII N-clamp – SNX2+SNX5 AlphaFold3 model.

**Table S1:**
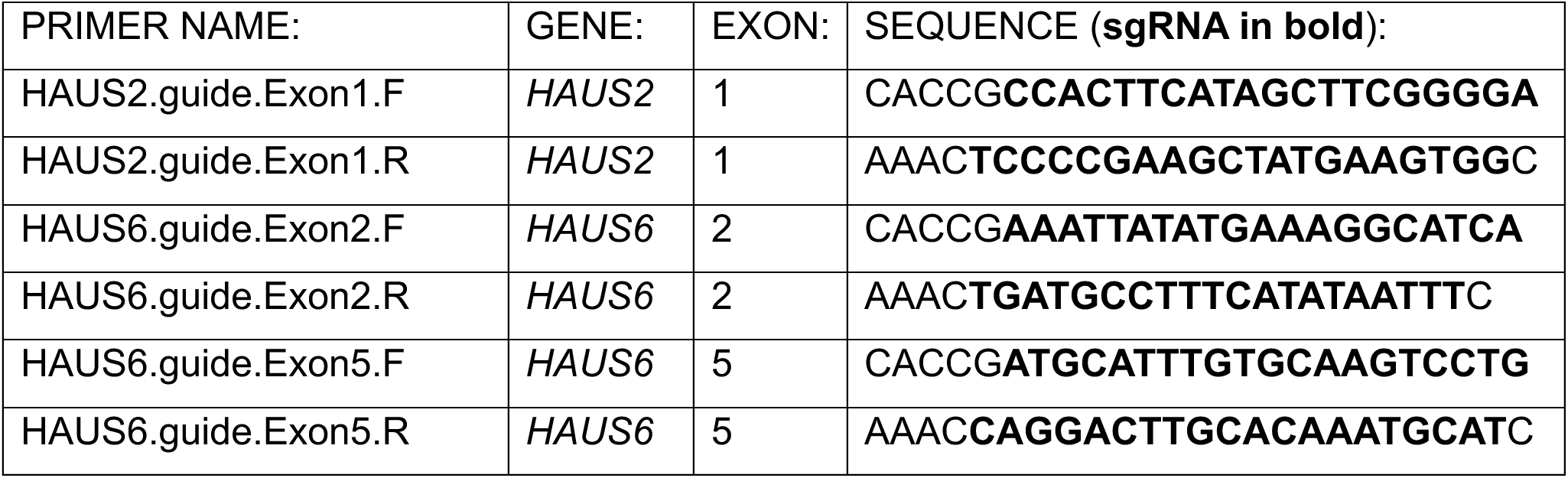
gRNAs.

**Table S2:**
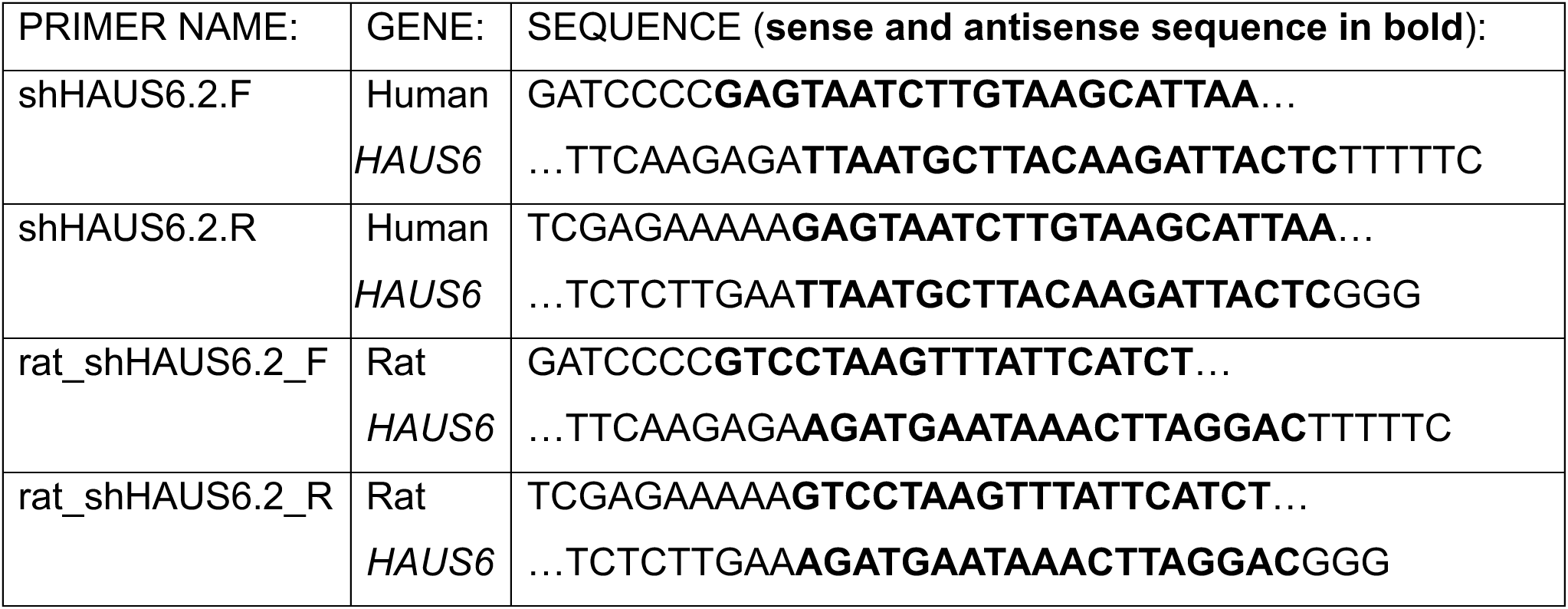
shRNAs.

## Notes

### Competing Interest Statement

The authors have declared no competing interest.

